# Insights into the glycobiology of *Flavonifractor plautii* PCM3108 clinical isolate: from morphology to characterization of a rare rhamnofuranose-containing cell-associated polysaccharide

**DOI:** 10.64898/2026.12.09.771959

**Authors:** Daria Artyszuk, Marcelina Pyclik, Pawel Migdal, Tomasz Goszczynski, Sabina Gorska, Wojciech Jachymek, Jolanta Lukasiewicz

**Author notes:** Corresponding author: Daria Artyszuk.

## Abstract

*Flavonifractor plautii* is a member of the human gut microbiota that has recently been associated with inflammatory bowel disease (IBD), yet little is known about the surface glycans that may mediate its interactions with the host. We report here the first comprehensive studies on poorly characterised *F. plautii* species, with emphasize on glycobiology. The *F. plautii* PCM 3108 strain isolated from a patient with ulcerative colitis was investigated in this regard. Conditions for the anaerobic cultivation in liquid medium at a 4 L preparative-scale working volume were optimised for the first time. Gram-staining revealed differences between phase of intensive growth and stationary phase. TEM and SEM images indicated the presence of numerous cells surrounded by a thin electron-lucent layer of variable thickness closely associated with the cell envelope. For the first time, unique cell-associated polysaccharide (PS) was isolated and analyzed using a combination of chromatographic, spectrometric, and nuclear magnetic resonance (NMR) and MALDI-TOF mass spectrometry. Analyses identified a rhamnose-rich linear polymer containing rare rhamnofuranose residues: [→2)-β-L-Rha*f*-(1→3)-β-L-Rha*f*-(1→]_n_ with *in vitro* proinflammatory and immunomodulatory activities in murine model. The PS activates human TLR2 and TLR4 reporter cell lines. The identification of a structurally distinct rhamnose-rich PS in *F. plautii* expands current knowledge of the glycobiology of this species and highlights a previously unexplored component of its cell surface. Given the reported association of *F. plautii* with IBD, these findings provide a foundation for future studies investigating the role of bacterial surface PSs in host-microbe interactions and disease-associated alterations of the gut microbiota.

**Graphical abstract:** 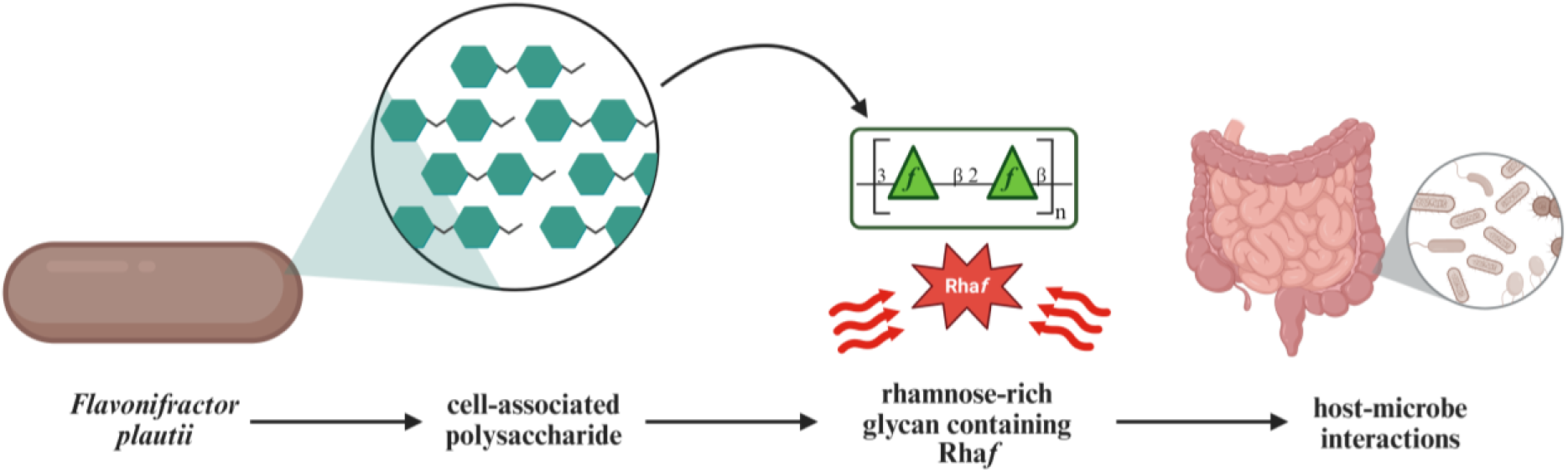

## Introduction

The human digestive tract is one of the most complex microbial ecosystems. The intestines are colonized by trillions of microorganisms, especially bacteria, which is the most numerous groups. Microbiota has a great influence over homeostasis and the development of many diseases, such as gastrointestinal cancer or inflammatory bowel disease (IBD).^1^ IBD refers to a group of long-term conditions that cause inflammation in the digestive tract and includes Crohn’s disease (CD) and ulcerative colitis (UC) which pathology is characterized by chronic inflammation of digestive tract. Although the aetiology of IBD remains unknown, many studies indicate that gut microbiota plays key role in the development of these diseases.^1,2^ The unrestrained activation of the intestinal immune system by some elements of the microbiota is probably a key event in the pathophysiology of IBD.^2^ It is known that patients with IBD have a greater amount of certain specific species of bacteria compared to healthy individuals.^3,4^ Similarly, in the case of irritable bowel syndrome (IBS), there are increasing number of evidence of the impact gut microbiota has on IBS onset and symptoms.^5^ However, the mechanism behind this phenomenon is still being investigated and more research is needed.

Indeed, dysbiosis in the distal gut is often determined by a decrease in the prevalence of strict anaerobes and an increased relative abundance of facultative anaerobic bacteria. Different bacteria have been implicated in the pathogenesis of IBD, including enterotoxigenic *Bacteroides fragilis*, adherent/invasive *Escherichia coli*, *Campylobacter jejuni*, *Listeria monocytogenes*, *Aeromonas hydrophila* and *Clostridioides difficile.*^3,4,6^ However, to date there is no evidence that a specific pathogen is responsible for IBD onset or relapse.

Recently*, Flavonifractor plautii* has been indicated as a potential marker of IBD, IBS and colorectal cancer (CRC) and it has key roles in the clinical classification of erosive lesions of the small bowel and chronic gastritis.^3–5,7^ The species is a part of the human gut microbiota, and it has been rarely isolated from human microbiota due its slow and problematic growth. The species is a strictly anaerobic, Gram-variable bacterium belonging to the Clostridiales.^8–11^ *F. plautii* is well known for its ability to metabolize a wide range of flavonoids in the gastrointestinal tract.^9,10,12–15^ However, it is the only one well characterized feature of this species. *F. plautii* is described by slow and often minimal growth, thus its phenotypic identification is a huge undertaking for microbiologists. Because the isolation and identification of *F. plautii* from polymicrobial specimens are technically demanding and time-consuming, this species has likely been underdetected and underreported in clinical microbiology.^16,17^

Many changes in species classification of *F. plautii* also do not make it easier to carry out an accurate characterization of these bacteria.^8–11^ In 1928, Seguin isolated anaerobic, motile organism and introduced the name *Fusobacterium plautii.*^8^ However, 54 years later the authors described cell wall structure of then *Fusobacterium plautii* as a homogeneous wall of a typical Gram-positive bacterium. Therefore, despite obtained the negative Gram staining results, *F. plautii* was characterized as Gram-positive, non-spore-forming – and contrary to the previous species description – as non-motile bacterium. These information with the biochemical properties of the known strains of this genus contributed to transfer *F. plautii* to the genus *Eubacterium*, as *Eubacterium plautii.*^11^ Nine years later, Winter et al. (1991)^9^ characterized a new species belonging to the Clostridiaceae family. *Clostridium orbiscindens* was an obligate anaerobe isolated from human faeces and able to degrade quercetin. The bacteria are Gram-variable, motile peritrichous rods.^9^ Another and so far, the last change in the classification of bacteria was in 2010.^10^ Based on genotypic and phenotypic similarities described above two species (*E. plautii* and *C. orbiscindens*) were reclassified as one, new species – *Flavonifractor plautii.*^10^ In this case, the only differences observed by authors between *C. orbiscindens* and *E. plautii* were motility and ability to produce spores by *C. orbiscindens*. Since then, *F. plautii* has been described as Gram-variable, straight or slightly curved rods, and some fusiform-shaped. The bacteria were described as 2-10 μm long and occuring singly or in pairs. Colonies characterised as circular, grey or white, smooth and non-haemolytic on sheep blood agar.^10^ On Brucella HK Agar formed colonies with haemolysis and green fluorescence under long-wave ultraviolet illumination (365 nm wavelength).^18^ Production of indole, H_2_S, motility and spore formation is variable, but the sporulation-specific gene spo*0A* is present.^10^ *F. plautii* can weakly ferment glucose, fructose, and ribose. As a result of reclassification, information about *F. plautii* can be found under four different species names.^8–11^ These prompted us to characterise poorly explored features of this species for the PCM 3108 strain isolated from a patient with UC, its morphology, growth and Gram-staining behaviour during anaerobic bioreactor cultivation, and cell surface-associated glycans that may contribute to its interaction with the host.

Although the impact of microbiota on the development of inflammatory diseases is not well understood, there are significant differences in the composition of the microbiota between IBD patients and healthy control group.^3,4^ Malham et al. (2019)^3^ described *F. plautii* as the species the most significantly associated with paediatric onset IBD. *F. plautii* was identified through 16S rRNA gene sequencing of faecal samples collected from patients with IBD, including 7 individuals with CD, 58 with UC, 8 with IBD unclassified (IBDU), and 34 healthy controls (HCs).^3^ Comparative analysis of the gut microbiota revealed *F. plautii* as the species most strongly associated with IBD, being almost absent in healthy individuals.^3^ The authors highlighted this observation as a novel finding requiring further validation. In addition to *F. plautii*, other taxa of interest included *Akkermansia muciniphila*, which was among the most informative species for discriminating between UC, CD, and healthy controls, and *Mediterraneibacter* (formerly decribed as *Ruminococcus*) *gnavus*, a species previously associated with more extensive IBD but found in this cohort to be linked with a lower risk of subsequent surgery.^3,4,19^

Significant differences in levels of bacterial genera have been used to non-invasive detection of gastrointestinal tract disorders. CRC is one of the most frequently diagnosed cancer world-wide, and it is responsible for high rates of mortality.^12^ According to the previously studies, *F. plautii* was significantly involved in gut microbial dysbiosis associated with colorectal cancer, and the most important in the clinical classification and prognosis assessment of CRC.^12,20–22^ Moreover, *F. plautii* is a key flavonoid-degrading bacterium. Degradation of flavonoids can minimize potential beneficial effects, such as protection of colonic cells from malignant transformation, and bioavailability of these compounds, for example in CRC-patients gut.^10,12,13^

Beyond its role as a gut commensal, *F. plautii* has been reported as a causative agent of bloodstream infections. To date, eleven cases of *F. plautii* bacteremia have been described, predominantly in immunocompromised individuals.^18,23–32^ In most cases, *F. plautii* was isolated as the sole organism from blood cultures, although the mechanisms underlying its apparent translocation remain unknown.^18,23–26,29–33^ Notably, over 90% of reported cases were associated with gastrointestinal diseases or conditions involving disruption of the intestinal barrier, including IBD and *C. difficile* colitis, supporting the hypothesis that bacteremia results from bacterial translocation across compromised intestinal mucosa.^18,23–32^

Although *F. plautii* has increasingly been reported in studies of the human gut microbiota, major gaps remain in our understanding of its physiology and ecological role. Information regarding its virulence factors, surface antigens, host-microbe interactions, metabolic adaptation to the intestinal environment, and mechanisms of persistence within the gut ecosystem is scarce. Furthermore, no cell-associated virulence- or fitness-related factors have been identified, and the molecular basis underlying the associations observed between *F. plautii* abundance and disease remains unclear. In comparison with well-established IBD-associated bacteria, such as adherent-invasive *Escherichia coli* (AIEC), which uses type 1 pili to adhere to and invade the intestinal epithelium, *Enterococcus faecalis*, whose enterococcal polysaccharide antigen (Epa) facilitates mucus penetration and biofilm formation, and enterotoxigenic *Bacteroides fragilis*, which produces the barrier-disrupting metalloprotease BFT (fragilysin), there is currently no information regarding virulence factors or host-interaction mechanisms in *F. plautii*.^6,34–38^

Nothing is known about the surface glycans of *F. plautii*, despite the suggestion of central role of bacterial polysaccharides (PSs) in cell envelope organization, microbial fitness, and host-microbe interactions. Consequently, the identification and structural characterization of surface-associated PSs may provide important insights into the biology of this poorly characterized gut bacterium.

To explore in future its possible link with IBD and other inflammatory diseases, a basic knowledge about *F. plautii* biology is essential. These prompted us to characterise poorly explored features of this species for the PCM 3108 strain isolated from a patient with UC, its morphology, growth and Gram-staining behaviour during anaerobic bioreactor cultivation, and cell surface-associated glycans that may contribute to its interaction with the host.

The *F. plautii* PCM 3108 strain isolated from a patient with UC, was investigated in this regard. We further isolated and structurally characterized a previously undescribed unique rhamnose-rich cell-associated PS produced by this clinical isolate. In addition, this study describes for the first time the scale-up of a pure culture of *F. plautii* from plate cultivation to 4 L bioreactor under anaerobic laboratory conditions, providing a basis for future studies addressing the biology, glycobiology, and potential pathogenic relevance of this emerging gut bacterium.

## Materials and methods

### Bacterial strains and growth conditions

The strain of *F. plautii* was isolated from human faecal sample from the patient with clinically diagnosed UC during an active relapse of the disease, who was also diagnosed with an active *C. difficile* infection (CDI). The *F. plautii* isolate was deposited at the Polish Collection of Microorganisms (PCM) under the number PCM 3108. Microbiota analysis was performed using selective culturing procedures, including an ethanol shock treatment to enrich for spore-forming bacteria, with particular emphasis on the isolation of *C. difficile.*^39^ Briefly, the 1 g of stool sample was treated with an equal volume of absolute ethanol and a mixed on a vortex. After 1 h incubation at room temperature, 0.1 mL of the sample was plated on Oxoid™ *Clostridium Difficile* Selective Medium (Thermo Fisher Scientific, USA). Bacteria were cultivated anaerobically in an anaerobic jar under an N_2_ atmosphere for 48-72 h.

### Anaerobic bioreactor culture

For biomass production, the identified strain was cultivated under anaerobic conditions and subsequently scaled up in a laboratory 4 L bioreactor. An inoculum was prepared in 400 mL BHI broth (Merck) supplemented with Oxoid™ *Clostridium Difficile* Selective Supplement (250 mg/L D-cycloserine and 8 mg/L cefoxitin) (Thermo Fisher Scientific, USA) and cultivated anaerobically at 37°C for 48-72 h. The resulting culture was transferred to the bioreactor at an inoculum size of 10% (v/v). For the PS isolation and growth kinetics analysis, the strain was cultivated in 4 L brain heart infusion (BHI) broth (Merck) supplemented with Oxoid™ *Clostridium Difficile* Selective Supplement (250 mg/L D-cycloserine and 8 mg/L cefoxitin) (Thermo Fisher Scientific, USA) in a BIOSTAT A plus bioreactor (Sartorius Stedim, Germany) at 37°C for 7 days. To maintain anaerobic conditions, a continuous stream of sterile high-purity N₂ was supplied at a flow rate of 0.1 vvm (400 mL/min) aeration rate, and the culture vessel was maintained under slight positive pressure throughout the cultivation period. Cells were harvested by centrifugation at 6600 × *g* (4°C, 20 min) and washed twice with PBS and freeze-dried. Species-level identification was performed using the MALDI Biotyper^®^ system based on matrix-assisted laser desorption/ionization time-of-flight mass spectrometry (MALDI-TOF MS; Bruker Daltonics, Germany) using the direct transfer method with α-cyano-4-hydroxycinnamic acid (HCCA) matrix.

### Microbial growth kinetics and Gram staining

Growth kinetics were monitored using DEN-1 densitometer (BioSan, Latvia) by measuring changes in culture density expressed in McFarland units at 24 h intervals over 7-days cultivation period. Uninoculated BHI medium served as the blank. Bacterial cells were dried on a clean slide, fixed by heat and stained with crystal violet (0.5%) and/or iodine (0.5%) and safranin (0.5%) reagents (Kolchem, Poland). Pictures were acquired using a light microscope with a magnification of 100x (Olympus BX43F, Evident Scientific, Japan).

### Scanning electron microscopy

Bacteria were washed gently with PBS and fixed by immersion in 2.5% glutaraldehyde in 0.1 M phosphate buffer, at pH 7.2 (POCH, Gliwice, Poland) for 24 h in 4°C. The samples were rinsed twice with PBS to remove the fixative. Dehydration in increasing concentrations of ethanol (25, 50, 60, 70, 80, 90, and 99.9%; POCH, Poland) was performed for 15 min per solution. The absolute ethanol was then rinsed off, and the samples were dried at room temperature. Next, the samples were covered with carbon layer (5 nm) using a Quorum machine (Quorum Technologies K975X, Fort Worth, TX, USA) and examined under a Zeiss Auriga 60 scanning electron microscope (SEM) (Carl Zeiss, Jena, Germany).

### Transmission electron microscopy

The samples were fixed in 2.5% glutaraldehyde (POCH, Poland) and centrifuged (5 min, 5000 × *g* 50 µL). The material was then passed through an ascending alcohol series (POCH from 30% to 99.8%) and embedded in epoxy resin (Agar Scientific, Stansted, UK). Contrasting was performed with 2% uranyl acetate (MicroShop, Piaseczno, Poland) (2 h) and 2% osmium tetroxide (Agar Scientific, Stansted, UK) (2 h) in the dark. Sections of 60 nm thickness were prepared from the resin blocks using an UltraMicrotome Leica EMUC7 (Leica, Wetzlar, Germany) and placed on copper grids (400 Mesh) with formvar film and carbon coating (Agar Scientific, Stansted, UK). Imaging was performed using a JEOL 1200 microscope (JEOL, Tokyo, Japan).

### Polysaccharide isolation and purification

*F. plautii* PS was isolated with two methods, from bacterial mass and from culture medium. In the first method, PS was extracted from the bacterial biomass following the procedure described by Górska et al. (2010)^2^ with modification according to Maciejewska et al. (2022),^40^ which involved harvesting the cells, PS release, centrifugation, and precipitation of PS from the supernatant, followed by treatment with DNase, RNase, and proteinase K and purification by size-exclusion chromatography. In the second approach, PS was isolated directly from the culture supernatant according to Yu et al. (2023),^41^ including removal of cells by centrifugation, precipitation of PS from the clarified medium, and subsequent purification steps to eliminate low-molecular-weight contaminants. For this procedure the control sample of medium was also isolated (Fig. S3).

### Size-exclusion chromatography

The crude PS (1.86 mg) was fractionated by size-exclusion chromatography, on a TSKgel^®^ G2500PW column (7.5 × 60 cm) (Tosoh Bioscience Ltd, Tessenderlo, Belgium) equilibrated with 0.05 M acetic acid. A Shodex (RI 102) differential refractometer (Showa Denko Europe GmbH, Munich, Germany) was used for monitoring of eluates. After lyophilisation, first predominant fraction (0.5 mg) was used for further analysis.

### SDS-PAGE electrophoresis

Purified PS samples were analyzed by SDS-PAGE according to the method of Laemmli (1970)^42^ using precast 12% Mini-PROTEAN^®^ TGX™ gels (Bio-Rad, Hercules, CA, USA). PS samples (1 mg/mL) were mixed with Laemmli sample buffer containing 50 mM Tris-HCl, 10 mM EDTA, pH 6.8, containing 4% SDS, 4% glycerol, and 0.001% bromophenol blue in the ratio 1:1, heated at 100°C for 20 min, and loaded (1 µg) onto the gel. Electrophoresis was performed in Tris-Glycine-SDS running buffer (25 mM Tris, 192 mM glycine, 0.1% SDS, pH 8.3) at a constant current of 30 mA per gel, until the dye front reached the bottom of the gel. The separated PS was silver stained according to the procedure described by Tsai and Frasch (1982).^43^

### Compositional analysis and analytical methods

Monosaccharides were examined as their alditol acetates by gas chromatography-mass spectrometry (GC-MS).^44^ The methylation analysis was carried out by the procedure of Ciucanu and Kerek.^45^ Alditol acetates and partially methylated alditol acetates were analysed by GC-MS, according to the method described previously,^45^ using a Thermo Scientific ITQ system with a ZebronTM ZB-5HT GC Capillary Column (30 m × 0.25 mm × 0.25 μm) (Thermo Fisher Scientific, Waltham, MA, USA), over the temperature program gradient from 150 to 270°C at 8°C/min. Two methods based on GC-MS detection were used for determining the absolute configuration of sugars. Monosaccharide standards were prepared alongside sample derivatisation. The first method involved the analysis of silylated butyl glycosides.^46^ Briefly, Thermo Scientific ITQ system using a ZebronTM ZB-5HT (Thermo Fisher Scientific, Waltham, MA, USA) GC Capillary Column (30 m × 0.25 mm × 0.25 μm) was used with temperature program gradient from 150 to 270 °C at 8 °C/min. The second method involved the analysis of acetylated octyl glycosides according to De Castro et. al (2010).^47^ The sample of PS was subjected to acid hydrolysis by incubation in 100 µL of 2 M trifluoroacetic acid (TFA) at 120°C for 2 h. Following hydrolysis, the samples were evaporated to dryness under a stream of air. The dried hydrolysates and the reference standards were subjected to octylation. Briefly, 100 µL of either R-(−)-octanol and 15 µL of acetyl chloride were added to each vial. The reaction mixtures were tightly sealed and incubated overnight at 60°C. Subsequently, the solvent was removed under a stream of air at 40°C. The residues were acetylated by adding 100 µL of pyridine and 50 µL of acetic anhydride, followed by incubation at 80°C for 30 min. The reagents were evaporated under a stream of air, and residual traces of pyridine were eliminated via co-evaporation with a few drops of toluene. Prior to GC-MS analysis, the resulting acetylated octyl glycosides were reconstituted in 200 µL of acetone.^47^ Shimadzu GC2100 pro-QP2020 single quadrupole GC-MS system using a Shimadzu SH-5MS GC capillary column (30 m × 0.25 mm × 0.25 μm) was used with temperature program gradient from 150 to 270 °C at 8 °C/min. The average molecular mass of the PS was measured by gel permeation chromatography on an OHpak SB-806M HQ column (8 × 300 mm, Shodex, Showa Denko Europe GmbH, Munich, Germany) calibrated with dextran standards (Mw 1, 5, 12, 25, 50, 80, 150 and 270 kDa) and equilibrated with 0.1 M ammonium acetate buffer. The column eluate was monitored with a refractive index detector (RI 102; Shodex).

### Partial acid hydrolysis

A sample of the PS (0.1 mg) was hydrolysed with 48% hydrofluoric acid (0.2 mL) at −20°C. The products were freeze-dried, and the hydrolysis progress was checked every 24 h by MALDI-TOF MS. The product obtained after 24 h was further analysed by MALDI-TOF MS.

### Mass Spectrometry

The MALDI-TOF mass spectra of PS were obtained in a positive ion reflectron mode by using an Ultraflextreme mass spectrometer (Bruker, Bremen, Germany). Samples were dissolved in water (1 mg/mL). The 2,5-Dihydroxybenzoic acid (10 mg/mL in 1:1 AcN/0.2 M citric acid [v/v]) was used as a matrix. External calibration was obtained with the Peptide Calibration Standard II (Bruker Daltonics, Germany). Ions were described according to the nomenclature of Domon and Costello.^48^

### Rhamnofuranose synthesis

The synthesis of methyl L-rhamnofuranosides was performed according to published procedures with minor modifications.^49,50^ Briefly, anhydrous L-rhamnose (1.00 g, 6.09 mmol) was dissolved in methanol (20 mL), and Amberlite IR-120 resin (H⁺ form, 5 mL), prewashed with methanol (100 mL), was added. The mixture was heated under reflux for 2 h and then allowed to cool to room temperature. The resin was removed by filtration, and the filtrate was concentrated under reduced pressure to give a sticky residue, which was further dried under reduced pressure for 24 h. The residue was dissolved in ethyl acetate/toluene (1:1, v/v; 10 mL) and purified by column chromatography on silica gel (ca. 100 mL bed volume) using stepwise gradient elution from 50% to 0% toluene in ethyl acetate, followed by 10% methanol in ethyl acetate. The first product-containing fraction was collected (20 mL) and concentrated under reduced pressure to afford an approximately equimolar mixture of methyl α-L-rhamnofuranoside and methyl α-L-rhamnopyranoside (56.41 mg, 0.316 mmol, 5.2% combined yield; *p*/*f* ≈ 1:1 by ¹H NMR).

### NMR spectroscopy

All nuclear magnetic resonance (NMR) spectra of PS were obtained at 298 K using an Avance III 600 MHz (Bruker BioSpin GmbH Rheinstetten, Germany) spectrometer equipped with 5 mm QCI cryoprobe in 3 mm tubes. PS samples were dissolved in 160 μL ^2^H_2_O using acetone as an internal reference (δ_H_ 2.225 ppm; δ_C_ 31.05 ppm). The signals were assigned by one- and two-dimensional experiments using correlation spectroscopy (COSY), clean total correlation spectroscopy (TOCSY), NUCLEAR Overhauser effect spectroscopy (NOESY), heteronuclear multiple-bond correlation (HMBC), heteronuclear single-quantum coherence-distortionless enhancement by polarization transfer (HSQC-DEPT), and HSQC-TOCSY. The absolute configurations of sugars were determined using ^1^H NMR spectroscopy by converting the PS hydrolysate components and relevant monosaccharide standards (L-Rha, D-Rha) into O-(*S*)-2-methyl butyrate derivatives, as described by York et al. (1997).^51^ For the NMR analyses, the samples were dissolved in acetoned6 (∼160 μL) and transferred to 3 mm diameter NMR tubes. One-dimensional NMR spectra for the derivatives were compared with the prepared reference monosaccharide derivatives. The spectra were acquired and processed using Topspin software (Bruker BioSpin GmbH, Germany) and analyzed using NMRFAM-SPARKY (version 1.470).^52^

### Stimulation of naïve splenocytes

Immunomodulatory potential of and isolated and purified PS from *F. plautii* PCM 3108 was tested *ex vivo* on splenocytes derived from naïve female Balb/c mice (8-12 weeks) according to the method described by Pyclik et al. (2021).^53^ Briefly, mice were euthanized by cervical dislocation. Spleens were aseptically removed and prepared by disruption of the tissues through a 70 µm cell strainer into medium RPMI 1640 (Sigma Aldrich, USA) supplemented with 10% inactivated fetal bovine serum (FBS) (Sigma Aldrich, USA), 100 U/mL of penicillin, 100 µg/mL streptomycin (Sigma Aldrich, USA), and 10 mM HEPES (Sigma Aldrich, USA). 5 × 10^6^ cells/mL of splenocytes were seed in 200 µL in 96-well flat-bottom plates. Isolated and purified PS in final concentrations of 50 µg/mL, 25 µg/mL, and 12.5 µg/mL were dissolved in PBS and used for cells stimulation (50 µl/well). The control splenocytes were incubated with a culture medium or 1 µg/mL of smooth ultra-pure O111:B4 LPS (Invivogen, USA). Cells were stimulated for 72 h during incubation at 37°C, 5% CO_2_. The concentration of cytokines (IL-6, IL-10, IFN-γ, TNF-α) was measured in supernatants by R&D Systems ELISA Kits. Two independent experiments were performed, each using three murine splenocyte preparations per group.

### Stimulation of bone marrow-derived dendritic cells

Naive female Balb/c mice (8-12 weeks) were euthanized by cervical dislocation. The mouse bone marrow precursors were isolated from femurs and tibias according to previously described method.^54^ Briefly, cells were rinsed from bones and cultured at a density of 4 × 10^6^ cells/mL on Petri dishes in 15 mL of RPMI 1640 medium with 10% FBS, 100 U/mL of penicillin, 100 µg/mL streptomycin and 20 ng/mL murine granulocyte-macrophage colony-stimulating factor (GM-CSF) (PeproTech^®^). Fresh medium was added on day 3 and 6, and cells were used in the experiment on day 7 of culture. BMDCs were seeded in concentration 0.5 × 10^6^ cells/well in 200 µL and 50 µL of PS sample was added. Control BMDCs were incubated with culture medium alone or stimulated with LPS. After 20 h of incubation, culture supernatants were collected, and the concentrations of murine cytokines (IL-6, IL-10, IL-12p70, TNF-α) were determined using R&D Systems ELISA Kits according to manufacturer’s instruction. Two independent experiments were performed, each using three BMDC preparations per group.

### Stimulation of HEK293-Blue^TM^ cells stably transfected with TLRs

HEK293 cells stably transfected with plasmids carrying the human (h) TLR2 or TLR4 purchased from InvivoGen (USA) and cultured according to the manufacturer’s recommendations. Briefly, cells were cultured (37°C, 5% CO_2_) in DMEM (Sigma Aldrich) with 10% FBS (Sigma Aldrich), 100 U/mL of penicillin, 100 µg/mL streptomycin (Sigma Aldrich,) and 100 µg/mL Normocin^TM^ (Invivogen) and selective antibiotics 1 x HEK Blue^TM^ Selection (Invivogen). After reaching 70% of confluency cells were collected with warm sterile PBS. TLR receptor activation was assessed using HEK-Blue^TM^ Detection medium. Cells were seeded into 96-well plates at a density of 5 × 10⁴ cells per well in 180 µL of detection medium. Subsequently, 20 µL of *F. plautii* PS solutions were added to obtain final concentrations of 50, 25, and 12.5 µg/mL. TLR2 agonist Pam3CSK4 (1 µg/mL, InvivoGen), and TLR4 agonist ultra-pure LPS O111:B4 ultra-pure (1 µg/mL, Invivogen) were used as positive controls (100% activation). Colorimetric changes were monitored over 6-16 h, and absorbance was measured at 630 and 650 nm. TLR activation was expressed as a percentage of the response induced by the respective positive control. At least two independent experiments were performed.

### Limulus Amebocyte Lysate (LAL) assay

Endotoxin contamination of the PS preparation was assessed using the Pierce™ LAL Chromogenic Endotoxin Quantification Kit (Thermo Scientific, USA) according to the manufacturer’s instructions.

### Statistical analysis

Data are presented as mean ± SD and differences were analyzed with one-way ANOVA together with Dunnett’s multiple comparisons. All statistical analyses and visualizations were prepared with the use of Graph Pad Prism version 9.

## Results

### F. plautii PCM 3108 isolation and culture

The *F. plautii* strain was isolated from the human faecal sample after ethanol shock treatment and anaerobic cultivation. Species identification by MALDI Biotyper^®^ system confirmed the taxonomic assignment of the clinical isolate (score 2.0-2.3). The strain anaerobic culture was successfully scaled up in a 4 L bioreactor to generate biomass for downstream analyses. Following 168 h of cultivation in a 4 L bioreactor, the mean dry biomass yield was 0.94 g per culture, corresponding to 0.23 g/L. Further, the strain was characterized in terms of growth kinetics, morphology, and Gram-staining characteristics. Semi-preparative scale of cultivation allowed for surface glycan identification, preparation, and structural analyses.

### Morphology and growth curve

Because *F. plautii* has previously been reported to exhibit Gram-variable staining characteristics,^18,27,55^ the staining behavior of the clinical isolate was evaluated throughout the cultivation process. Growth kinetics were monitored in a 4 L bioreactor using densitometric measurements expressed in McFarland units, and Gram staining was performed at defined cultivation time points (Fig. S1).

Growth curve analysis demonstrated that cell density increased gradually throughout the cultivation period and stabilized after approximately 120 h (Figure S1). To maximize biomass recovery, cultures were harvested after 144 h. Gram-stained preparations showed a consistently rod-shaped population with Gram-variable staining patterns and heterogeneity in cell length and staining intensity (Fig. 1 a-b). The 144 h culture (Fig. 1b) appeared more intensely stained than the 72 h culture (Fig. 1a). However, this observation may be influenced by the substantially higher cell density in the later-stage culture.

**Fig. 1.**
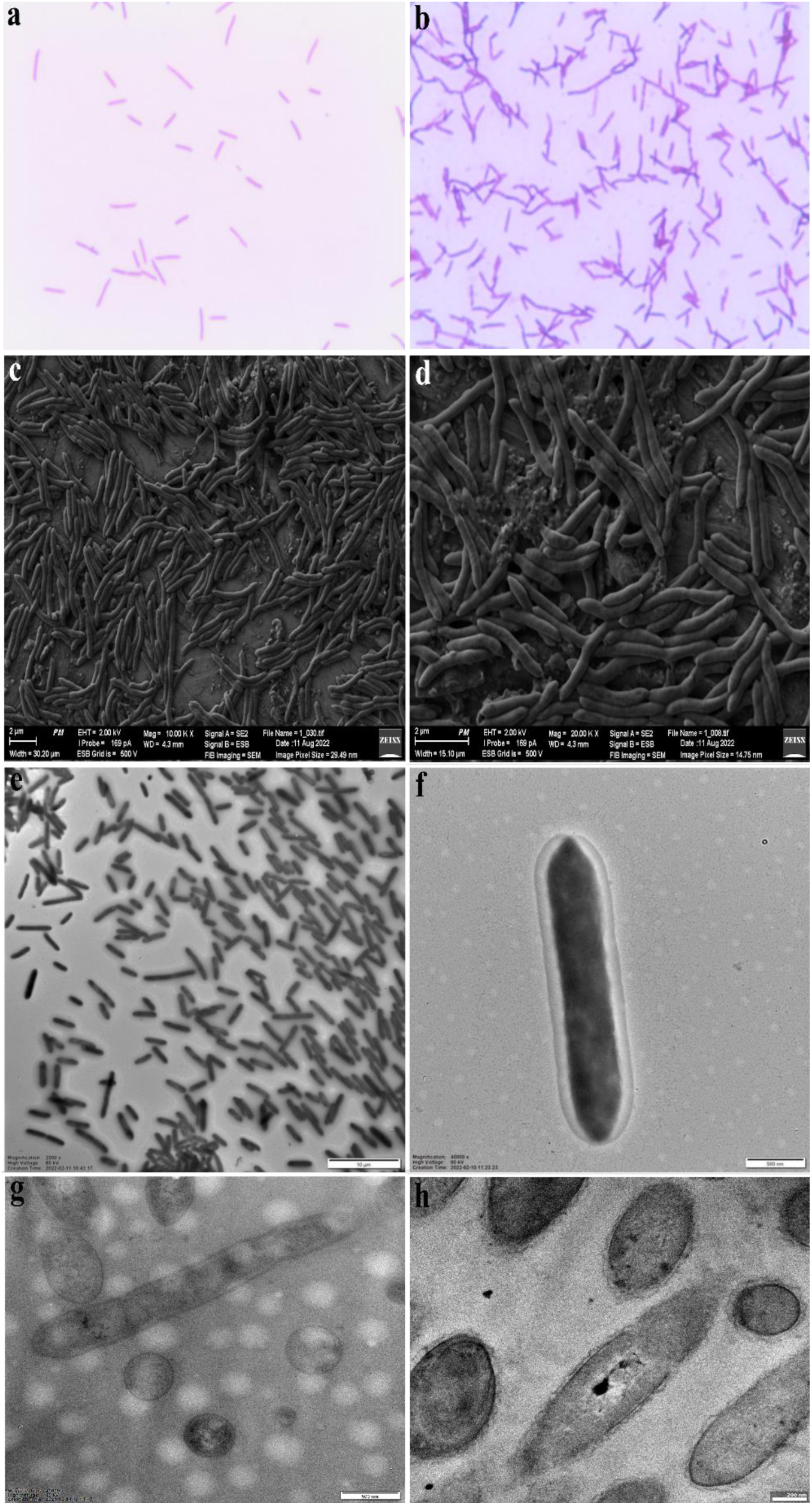
Morphological characterization of *F. plautii* PCM 3108. Gram staining of cultures grown at 72 h (a) and 144 h (b) with 10 µm scale bar; SEM analysis at 2 µm scale (white bars) showing the morphology of *F. plautii* PCM 3108 (c-d); TEM images of bacterial aggregates at 10 um scale (e), and a single bacterial cell (f), analysis at 500 nm scale (white bars); and TEM cross-sections of bacterial cells, revealing internal cellular ultrastructure (500 and 200 nm, respectively) (g-h).

Next, the PCM 3108 clinical isolate was examined by SEM and TEM microscopy. SEM revealed a dense population of rod-shaped bacterial cells with relatively uniform morphology and smooth cell surfaces ranging from approximately 2 to 5 μm in length (Fig. 1c-d). Cells frequently formed compact aggregates and exhibited extensive cell-to-cell contacts. No extensive extracellular matrix was observed; however, the close association of neighboring cells suggested the presence of surface-associated material contributing to cell aggregation.

Moreover, TEM confirmed the rod-shaped morphology of the bacterial cells ranging approximately 2 to 8 μm in length and revealed a homogeneous population differing primarily in cell length (Fig. 1e-h). At lower magnification, numerous cells were surrounded by a thin electron-lucent layer of variable thickness (Fig. 1e). Higher-magnification images demonstrated that this layer was closely associated with the cell envelope and surrounded individual bacterial cells rather than forming an extensive extracellular network (Fig. 1f-h). These observations may be consistent with the presence of a cell wall-associated PS layer.

### F. plautii synthetises rhamnofuranose-containing polysaccharide

To assess the ability of *F. plautii* PCM 3108 to produce surface-associated and extracellular glycans, two extraction methods were used for PS isolation, from bacterial mass and from culture medium. Both crude preparations of PSs were purified by size-exclusion chromatography on a TSKgel^®^ G2500PW column (7.5 × 60 cm) (Tosoh bioscience, Tessenderlo, Belgium) equilibrated with 0.05 M acetic acid (Supplementary Fig. S2).

All fractions were examined by NMR spectroscopy (data not shown). The homogenous PS fraction was identified only in samples obtained from bacterial mass as fraction 1 (Supplementary Fig. S2a), which was supported by the preliminary interpretation of the ^1^H NMR and ^1^H,^13^C HSQC-DEPT spectra (Fig. 2a,c). The one-dimensional ^1^H NMR spectrum of the PS indicated the presence of two major anomeric protons (A1 and B1) and proton signals characteristic for the methyl groups of deoxyhexoses (A6, B6) (Fig. 2b).

**Fig. 2.**
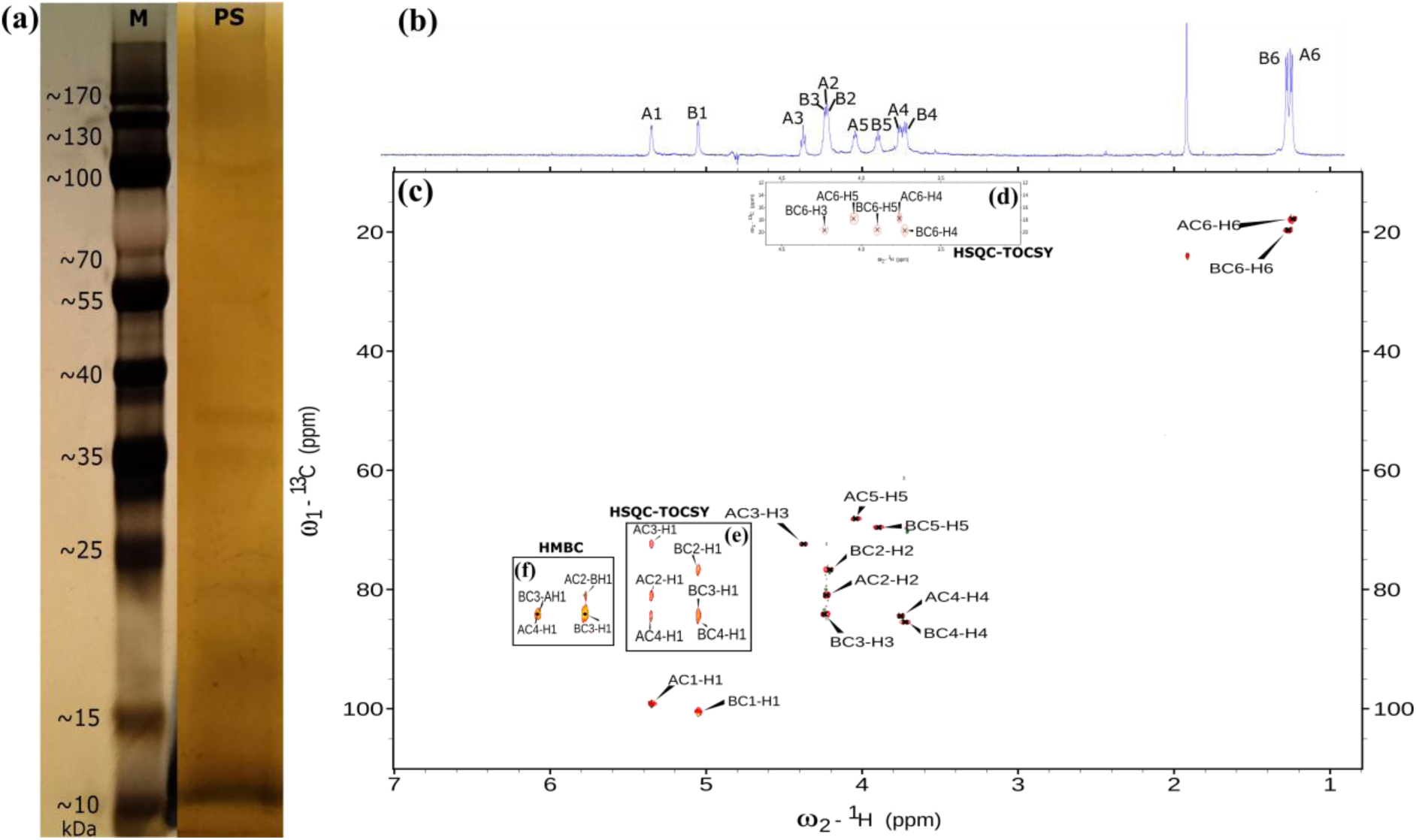
Structural analysis of *F. plautii* PCM 3108 PS. SDS-PAGE profile of the PS and molecular weight markers, M (a). 600 MHz ^1^H NMR spectrum of the PS (b). ^1^H, ^13^C HSQC-DEPT spectrum (c) with overlayed insets of relevant selected regions of the ^1^H,^13^C HSQC-TOCSY (insets d, e), ^1^H,^13^C HMBC (inset f). The scales are normalized to the scale of the HSQC-DEPT where appropriate. The capital letters refer to carbohydrate residues, as shown in Table 1. The numbers refer to protons and carbon atoms in the appropriate residues. Spectra were recorded at 298 K.

**Table 1.** ^1^H and ^13^C NMR chemical shifts and selected inter-residue correlations from NOESY and HMBC spectra of cell-wall associated PS isolated from *F. plautii* PCM 3108.

| **Chemical shifts (ppm)** |  |  |  |  |  |  |  | **Selected inter-residue NOE and<sup>3</sup>*J*<sub>H,C</sub> connectivities** |  |
| **Residue<sup>#</sup>** |  | **H1<br>C1** | **H2<br>C2** | **H3<br>C3** | **H4<br>C4** | **H5<br>C5** | **H6<br>C6** | **H1/C1 connectivities to** | **Inter-residue atom /residue** |
|---|---|---|---|---|---|---|---|---|---|
| A | →2)-β-L-Rha*f*-(1→ | 5.35<br>99.2 | 4.23<br>81.0 | 4.37<br>72.5 | 3.76<br>84.5 | 4.04<br>68.1 | 1.23<br>17.8 | 4.24<br>84.1 | H3, C3 of **B** |
| B | →3)-β-L-Rha*f*-(1→ | 5.05<br>100.5 | 4.21<br>76.7 | 4.24<br>84.2 | 3.73<br>85.5 | 3.90<br>69.6 | 1.26<br>19.7 | 4.23<br>81.0 | H2, C2 of **A** |

<sup>#</sup> The *J*<sub>C-1, H-1</sub> constants 170 Hz were observed for A and residues B.

The yield of the PSs (fraction 1) isolation from bacterial mass obtained from 4 L culture was 0.3% (0.5 mg). High-molecular weight fractions (1a-b, 2a-b) collected for sample isolated from the culture medium (Supplementary Fig. S2b) contained highly heterogenic carbohydrates characterised by structure differing from the cell-derived PS (data not shown).

The average molecular weight of the PS was estimated by size exclusion chromatography to be ∼17.5 kDa (data not shown). The PS was separated in 12% SDS-PAGE and silver stained (Fig. 2a). The profile showed weakly stained fractions in the region between 10 kDa and 25 kDa in agreement with average molecular weight of the PS. Sharp bands most likely originated from proteins contaminants.

The PS isolated from bacterial mass was further analyzed by chemical methods and NMR spectroscopy. Sugar analysis of the obtained alditol acetates derivatives by GC-MS indicates the presence of rhamnose (Rha) (Supplementary Fig. S3a), what was additionally verified by spiking PS derivatives with alditol acetate of L-Rha standard (Supplementary Fig. S3b).

Methylation analysis carried out to determine the linkage position of constituents of the PS showed the presence of the following partially methylated alditol acetates (PMAA): 1,2,4-tri-*O*-acetyl-3,5-di-*O*-methylrhamnitol derivative of the →2)-Rha*f*) and 1,3,4-tri-*O*-acetyl-2,5-di-*O*-methylrhamnitol (derivative of the →3)-Rha*f*) (Supplementary Fig. S4a). Mass spectra of these PMAA showed primary and secondary fragments [supporting the presence of →2)-Rha*f* and →3)-Rha*f*]. Particularly ion at *m/z* 59 indicated the presence of deoxyhexoses in furanose form and was formed by fission between C-5 and C-4. Secondary fragments were also observed and formed from the primary ones by single eliminations of methanol (32 m.u.) and acetic acid (60 m.u.) (Supplementary Fig. S4b-c).

To support Rha*f* identification and due to the lack of commercially available standard, it was necessary to synthesize Rha*f*. The protocols of Stanĕk et al. (1985)^49^ and Harper et al. (2013)^50^ were used and equimolar mixture of methyl α-L-rhamnofuranoside (α-L-Rha*f-Me*) and methyl α-L-rhamnopyranoside (α-L-Rha*p-Me*) (Fig. S5) were obtained (≈ 1:1 ratio according to ^1^H NMR) (integration data not shown). Chemical shifts of the obtained mixture of compounds are shown in Table S1. Contrary to published protocols, no β anomers (β-Rha*f*-*Me* and β-Rha*p*-*Me*) were obtained, probably due to the longer heating under reflux.

The obtained mixture of standards was subsequently used as a reference material for absolute configuration analysis. Absolute configuration of constituents was determined by NMR spectroscopy according to the method described by York et al. (1997),^51^ since any volatile derivatives were observed using two classical methods based on GC-MS.^46,47^ Degradation of 6-deoxyhexoses in strong acidic conditions was previously reported for some LPS-derived PSs.^56,57^ Comparative analyses of the ^1^H NMR spectra of O-(*S*)-2-methyl butyrate derivatives (SMB) of the PS hydrolysate and the SMB-derivatives of the selected standards of Rha revealed the presence of L-Rha and supported conclusions about L-Rha*f* (Fig. 3).

**Fig. 3.**
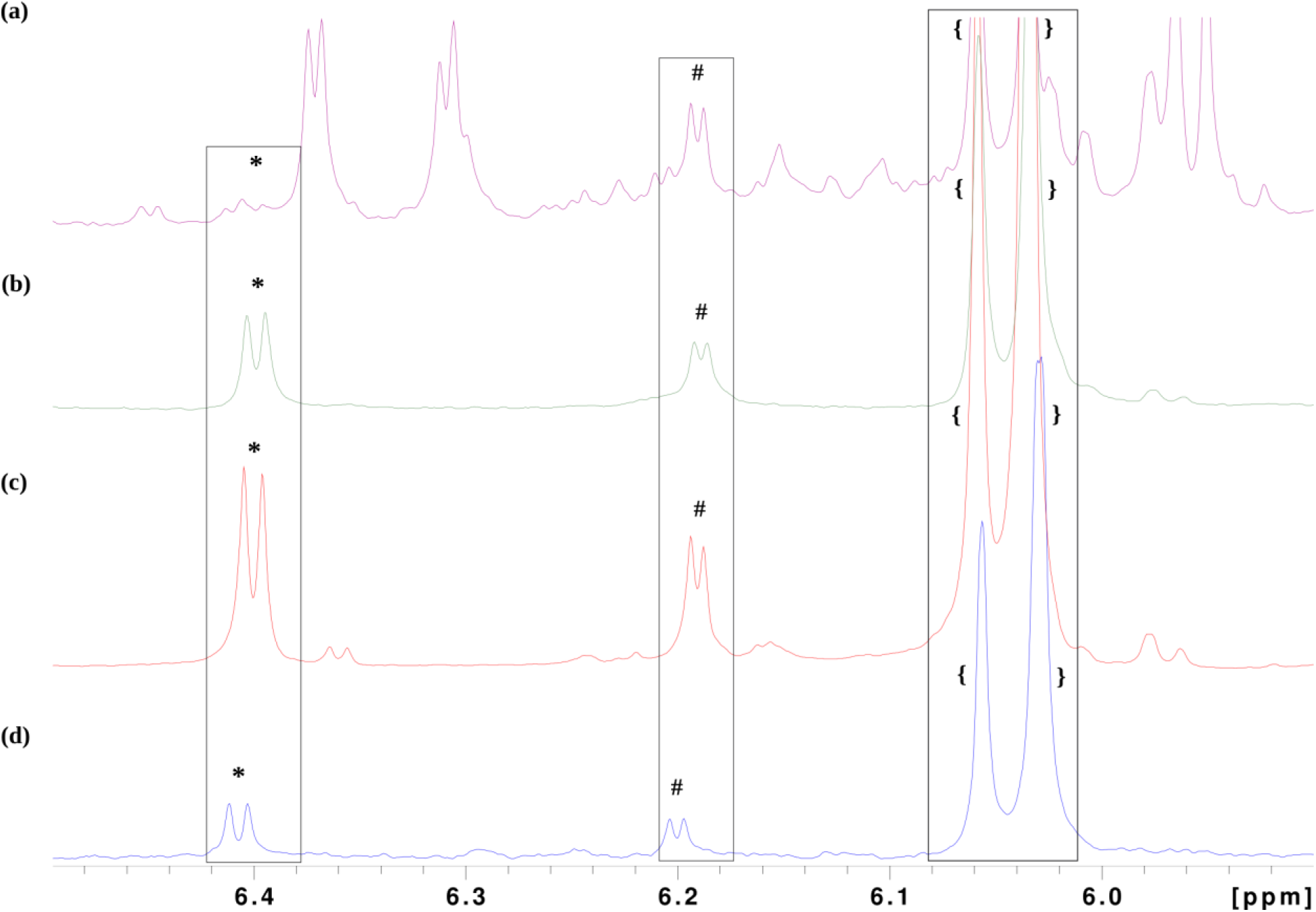
Comparison of NMR spectral profiles in the range of 5.9-6.5 ppm for O-(*S*)-2-methyl butyrate derivatives of the *F. plautii* PCM 3108 PS components (a) and monosaccharide standards of the synthetised: L-Rha*f*/L-Rha*p* (b), L-Rha*p* (c) and D-Rha*p* (d). The signs “{}, #, *” indicate the standard signals identified in the PS. The spectra were obtained for acetone (acetone-d_6_) solutions at 25°C and calibrated to the internal reference of acetone-d_6_ (*δ* 2.05 ppm). Signals observed for the PS outside the frames may come from contaminants; however no other PSs were detected in collected NMR spectra.

The structure of *F. plautii* PCM 3108 PS was assigned by the two-dimensional homonuclear [^1^H, ^1^H COSY (Fig. S6a), ^1^H, ^1^H TOCSY, and ^1^H, ^1^H NOESY (Fig. S6b)] and heteronuclear (^1^H, ^13^C HSQC-DEPT, ^1^H, ^13^C HMBC, ^1^H, ^13^C HSQC-TOCSY, and ^1^H, ^31^P HMBC) NMR experiments. All spin systems were identified, and the ^1^H and ^13^C NMR chemical shifts are presented in Table 1. The NMR analysis of the ^1^H, ^13^C HSQC-DEPT spectrum showed two major anomeric protons (A1, B1) and CH_3_ signals (A6, B6) characteristic for deoxysaccharides (Rha) (Fig. 2c and Table 1).

The ^1^H, ^31^P HMBC NMR spectrum (data not shown) showed the absence of phosphate groups. Moreover, the presence of unsubstituted A4 and B4 carbon atom signals at σ 80-86 ppm region, together with data obtained from methylation analysis, indicated that A and B residues are Rha*f*.

Residue **A** with the H1/C1 signals at δ 5.35/99.2 ppm, ^3^*J*_H-1-H-2_ ∼4.4 Hz ^1^*J*_C-1,H-1_ ∼170 Hz, was assigned as the 2-substituted β-L-Rha*f* from the high chemical shifts of the C2 (81.0 ppm) – its value affected by glycosylation deshielding – shift +8 ppm relative to the unsubstituted residue, and C4 (84.5 ppm), C3 (72.5 ppm) as well as C5 shifts similar to the published data of the methyl β-L-rhamnofuranoside^49^ as well as the signals for an exocyclic CH_3_ group (1.23 ppm, 17.8 ppm). Residue **B** with the H1/C1 signals at δ 5.05/100.5 ppm, ^3^*J*_H-1-H-2_ ∼4 Hz ^1^*J*_C-1,H-1_ ∼170 Hz was identified as the 3-substituted β-L-Rha*f* from the high chemical shift values of the C2 (76.7 ppm), C3 (84.2 ppm) showing the strong glycosylation effect (+12.5 ppm) relative to the unsubstituted residue, and C4 (85.5 ppm) and the signals for an exocyclic CH_3_ group (1.26 ppm, 19.7 ppm). The relatively low C1 carbon chemical shift values (100.5; 99.19 ppm) corroborated β anomeric conformation of both L-Rha*f* residues, as the values reported for methyl β-L-rhamnofuranoside and methyl α-L-rhamnofuranoside were 103 ppm and 109 ppm, respectively. The furanosidic ring form of both residues is further confirmed by ^3^*J*_C-H_ connectivities between C-1 and H-4, H-3 and C-2, and between H-3 and C-5 observed in the HMBC spectrum for both residues as was also observed for the methyl β-L-rhamnofuranoside standard (data not shown) and as for Gal*f* published data.^58^ Moreover, the NMR data did not fit the published data for L-Rha*p* further confirming the furanose ring of the *F. plautii* PCM 3108 PS constituents. The measured chemical shifts were in general agreement and characteristic with those published for the β-L-Rha*f.* ^49,50^

The sequence of monosaccharides in the PS was identified by ^1^H,^1^H NOESY (Fig. S6b) and ^1^H,^13^C HMBC experiments (Fig. 2c, Table 1), showing inter-residue connectivities between the adjacent A and B sugars: [→2)-β-L-Rha*f*-(1→3)-β-L-Rha*f*-(1→]_n_. Furthermore, the BH1-AH1 NOE connectivity confirmed (1→2) glycosidic linkage between B and A residues.

The elucidated structure of the PS isolated from *F. plautii* PCM 3108 was confirmed by matrix-assisted laser-desorption/ionisation time-of-flight (MALDI-TOF) mass spectrometry recorded for the PS partially hydrolysed for 24 h at -20°C. The mass spectrum of the partially hydrolysed PS (Fig. 4) showed a series of [M+Na]^1+^ ions up to *m/z* ∼4,500 separated by ∼292 Da attributed to identified repeating unit consisting of two Rha*f*. For example, ions at *m/z* 1793.66, 2085.74, 2377.82, 2669.91, 2961.99, 3254.05, 3546.13, 3838.25, and 4129.30 attributed to PS built up of 12, 14, 16, 18, 20, 22, 24, 26 repeating units (RU). Additionally, some ions (*m/z* 3108.01, 3692.15) differing by 146 u. from the principal ion series were attributed to Rha monosaccharide mass difference.

**Fig. 4.**
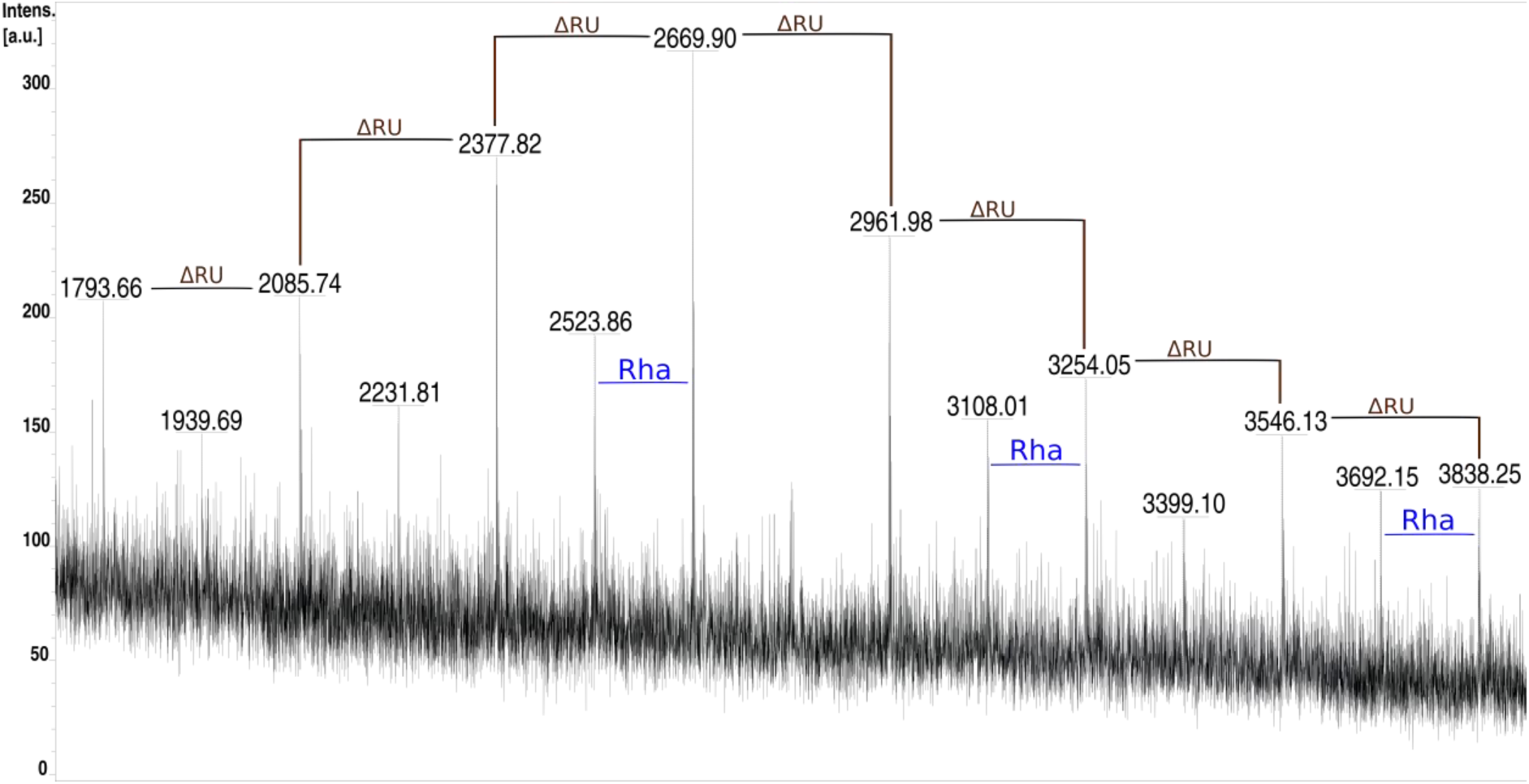
MALDI-TOF mass spectrum of the *F. plautii PCM* 3108 PS following 24 h hydrofluoric acid (HF) hydrolysis. ΔRU -mass difference attributed to the PS repeating unit (292 u.).

### F. plautii PCM 3108 PS induces cytokine production in splenocytes from naïve mice

The immunostimulatory properties of the purified *F*. *plautii* PSs were evaluated in splenocytes isolated from naïve female Balb/c mice (Fig. 5). Stimulation with PS significantly increased IL-6 production, with a concentration of approximately 100 pg/ml across all tested PS concentrations (Fig. 5a). TNF-α production was significantly increased following stimulation with PS at concentrations of 50 µg/mL and 25 µg/mL of PS compared with the medium control (Fig. 5b). Although a trend towards increased IL-10 was observed, the differences were not statistically significant (Fig. 5c). Similarly, PS stimulation did not significantly affect IFN-γ production, despite increased mean cytokine levels in some treatment groups (Fig. 5d).

**Fig. 5.**
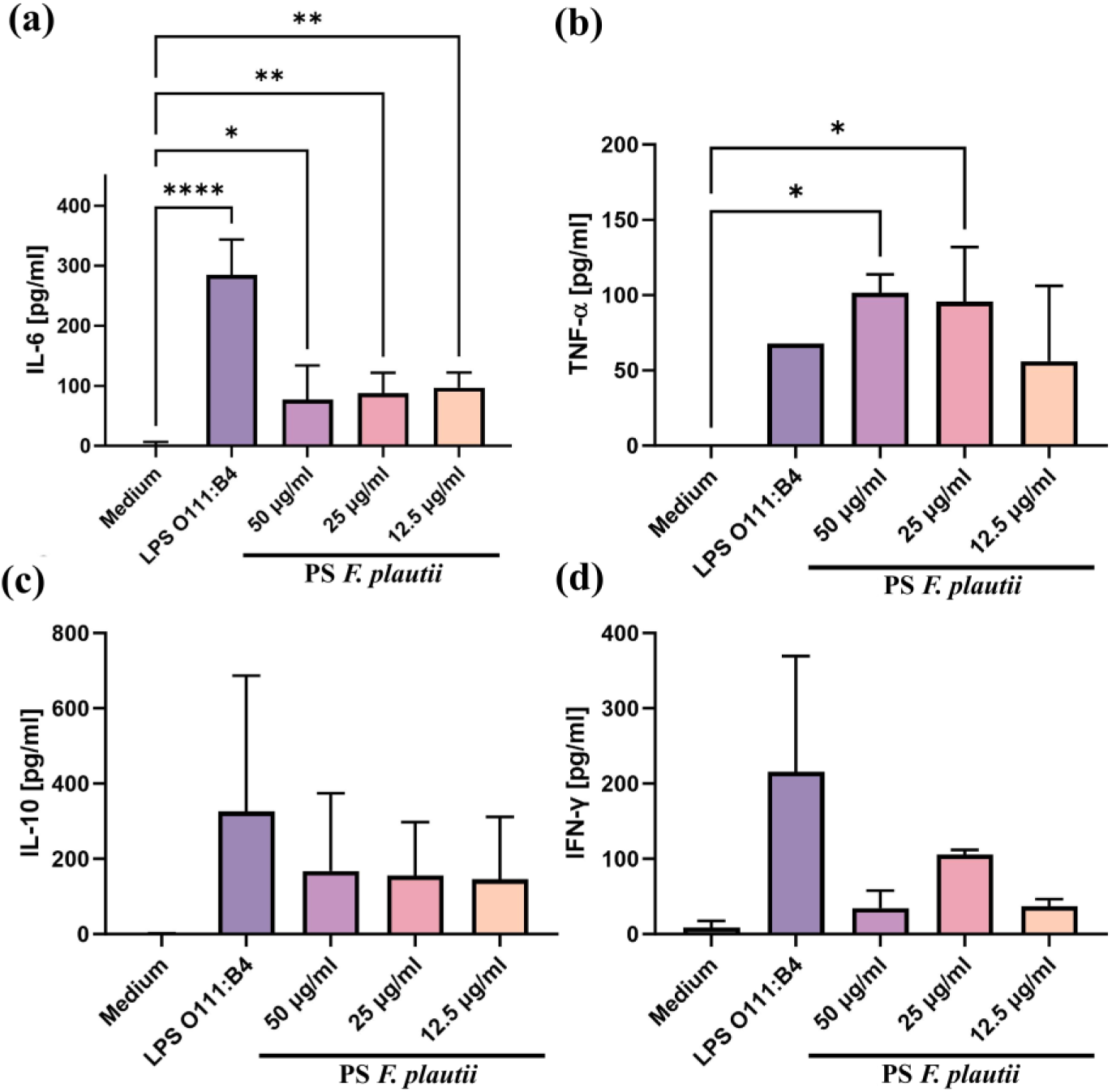
Effect of *F. plautii* PS on cytokine production in murine splenocytes. The levels of IL-6 (a), TNF-α (b), IL-10 (c), and IFN-γ (d) was measured by ELISA in culture supernatants after 72 h stimulation with PS. Culture medium alone and ultrapure *E. coli* O111:B4 LPS served as negative and positive controls, respectively. Values are pooled from two independent experiments. Significant difference between negative control (medium) and PS was estimated by One-way ANOVA Dunett’s multiple comparison test, *p<0.05, **p<0.01, ****p<0.0001.

### F. plautii PCM 3108 PS induces cytokine production in murine bone marrow-derived dendritic cells

The effect of *F. plautii* PS on cytokine production was further evaluated in murine bone marrow-derived dendritic cells (BMDCs). Stimulation with PS at 50 µg/mL significantly increased the production of IL-6, TNF-α, and IL-10 with cytokine levels comparable to those induced by LPS (Fig. 6). In contrast, cytokine levels following stimulation with PS at 25 and 12.5 µg/mL were below the detection limits of the respective assays. IL-12p70 remained undetectable following PS stimulation at all tested concentrations (data not shown).

**Fig. 6.**
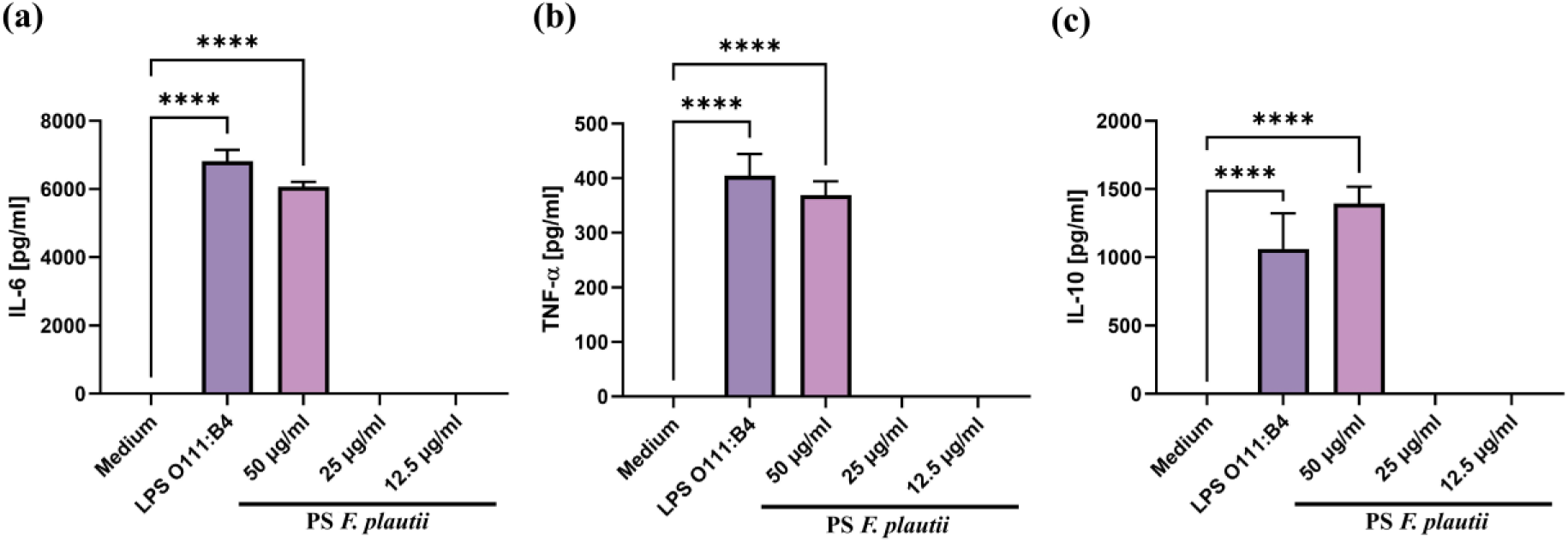
Effect of *F. plautii* PS on cytokine production in murine BMDCs. The levels of IL-6 (a), TNF-α (b), and IL-10 (c), was measured by ELISA in culture supernatants after 20 h stimulation with PS. Culture medium alone and ultrapure *E. coli* O111:B4 LPS served as negative and positive controls, respectively. Values are pooled from two independent experiments. Significant difference between negative control (medium) and PS was estimated by One-way ANOVA Dunett’s multiple comparison test, *p<0.05, **p<0.01, ****p<0.0001.

### Activation of human TLR2 and TLR4 by F. plautii PCM 3108 PS preparations

To investigate the potential involvement of Toll-like receptors in the recognition of *F. plautii* PS, HEK293 reporter cells expressing human TLR2 (hTLR2) or TLR4 (hTLR4) were stimulated with the purified PS preparation, and receptor activation was assessed using a colorimetric assay after 12 h (Fig. 7). The PS preparation induced hTLR2 activation at concentrations of both 50 µg/mL and 25 µg/mL, with responses comparable to that induced by the positive control (Fig. 7a). Activation of hTLR4 was also observed, and receptor activation was still observed even after the degradation of LPS indicating of endotoxin contamination of environmental origin. The level of TLR4 activation with PS was 50% of the value observed with LPS, which served as the positive control (Fig. 7b).

**Fig. 7.**
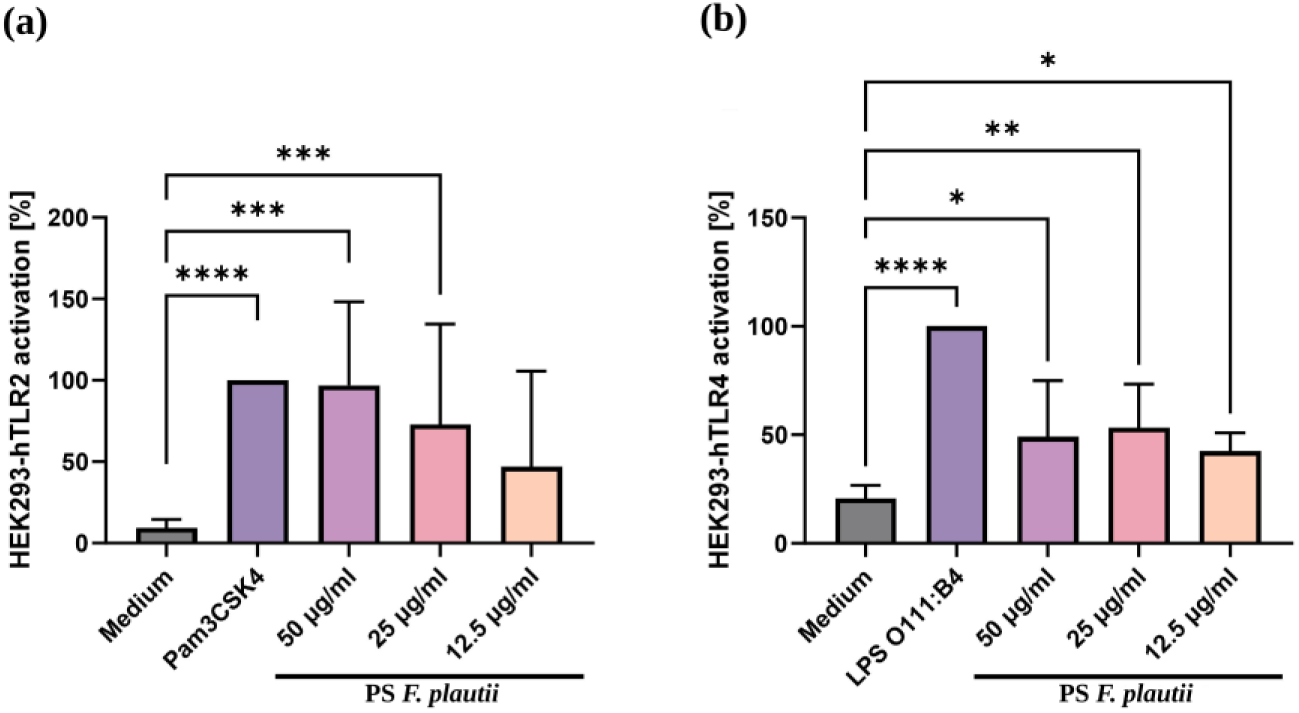
Recognition of *F. plautii* PS by the innate immune receptors. Activation of hTLR2 (a) and hTLR4 (b) were determined after 12 h using stably transfected HEK 293 cells. Results were presented as percentage of receptor activation of appropriate ligand: for TLR2 receptor 10 ng/mL Pam3CSK4, and for TLR4 1 μg/mL of ultra-pure *E. coli* O111:B4 LPS were used (as 100% activation). Medium served as negative control. Significant difference between negative control (medium) and PS was estimated by One-way ANOVA Dunett’s multiple comparison test, *p<0.05, **p<0.01, ***p<0.001, ****p<0.0001.

## Discussion

We report here the first comprehensive studies on poorly characterised *F. plautii* species. In this study, we developed conditions for the anaerobic cultivation of *F*. *plautii* in liquid medium at a 4 L working volume. Gram-staining revealed differences between phase of intensive growth (72 h) and stationary phase (144 h), with more intense staining in stationary phase. We provide TEM and SEM images that indicated the presence of numerous cells surrounded by a thin electron-lucent layer of variable thickness closely associated with the cell envelope that might suggest the presence of a cell wall PS layer. Indeed, the PS fraction was isolated from bacterial mass suggesting glycolipid nature of this surface antigen. Moreover, such PS was not observed in extracellular environment and was characterised by unique chemical structure [→2)-β-L-Rha*f*-(1→3)-β-L-Rha*f*-(1→]_n_ with rare sugar constituent, Rha*f.* Elucidation of this chemical structure was supported by chemical synthesis of the standard (α-L-Rha*f-Me)*, that was not commercially available and required comprehensive analytical approach. To better decipher the role played by this unique PS/glycolipid in host-microbiota interactions, murine cytokine production (IL-6, IL-10, IL-12p70, and TNF-α) and human TLR2 and TLR4 activation were analysed *in vitro* after PS stimulation of murine splenocytes (72 h), BMDCs (20 h), and human HEK293 cell line (12 h) respectively. Statistically significant results were observed only for pro-inflammatory TNF-α and proinflammatory and multifunctional IL-6 in murine splenocytes. The BMDCs responded producing IL-6, IL-10, and TNF-α, however, only for the lowest PS dose of 50 µg. Thus, we provide the first comprehensive report on morphology, growth, and potential virulence factor and surface antigen of *F. plautii* triggering inflammation in *in vitro* models.

Changes in species classification of *F. plautii* make it challenging to carry out an accurate characterization of these bacteria.^8–11^ Therefore, comprehensive characterization of the most important features of this species in a single strain constitutes a valuable contribution to our understanding of this microorganism.

Gram staining of *F. plautii* has previously been reported to reveal Gram-variable, initially showed Gram-negative rods, followed by the appearance of Gram-positive rod forms at a later stage. Although all preparations of *F. plautii* PCM 3108 showed rod-shaped cells, differences were observed in cell length distribution, degree of pleomorphism, and staining intensity. This staining variability was a known characteristic of *F. plautii* explained by alterations in the bacterial cell wall following exposure to oxygen, similarly as in *Eubacterium*, in which it is characteristic for older cultures.^10,18,32^ This variability and its underlying causes is a well-recognized feature among anaerobic bacteria.^59,60^ The Gram-variability also may be the result of the morphological changes during the growth cycle of the bacterial cell in culture. A similar situation occurs with the cultivation of bacteria of the genus *Clostridium*. In many studies, these bacteria are described as Gram-variable.^59–61^ One of the hypotheses explaining this phenomenon is the rapid division and elongation of the bacterial cell in the exponential phase and the failure of peptidoglycan metabolism to follow cell growth. As a result, at certain stages the bacterial cells have a thinner cell wall that does not retain the dye in the cell, with the consequent Gram-negative staining of Gram-positive bacteria.^61^ *F. plautii*, similarly, to *Clostridium* spp., may demonstrate Gram-negative staining, and therefore caution is warranted when interpreting Gram-stain results, as misclassification could influence the choice of empiric antimicrobial therapy.^25^ Taken together, the Gram-staining results highlighting the pronounced phenotypic plasticity of *F. plautii,* typical of anaerobic Gram-variable bacteria.

Previous studies described the cell-envelope structure of *F. plautii* ATCC 29863, formerly named *Eubacterium plautii*, and reported SEM and TEM-based observations of the species. Thin-section electron microscopy revealed elongated cells surrounded by a multilayered cell envelope, including a densely stained layer interpreted as peptidoglycan.^11^ A later study documented the morphology of *F. plautii* by SEM and described rod-shaped cells ranging from approximately 2 to 5 μm in length, exhibiting a rough cell surface and lacking visible flagella.^15^ In the present study, SEM and TEM were used to examine *F. plautii* PCM 3108 cultivated under anaerobic conditions in a 4 L bioreactor. Consistent with previous observations, the strain displayed a characteristic rod-shaped morphology and a well-defined cell envelope structure. The length of the PCM 3108 cells isolated from liquid culture ranged from 2 to 8 µm and lacking visible flagella. SEM analysis further demonstrated the tendency of investigated cells to form aggregates, whereas TEM revealed a thin electron-lucent layer associated with the bacterial envelope (Figure 1a-b). This result might suggest the presence of an extracellular matrix. Based on this observation, we hypothesized that *F. plautii* may produce exopolysaccharides or cell-associated glycolipids important for its viability and host-microbiota interactions.

The majority of previous studies were based on microbiome analyses and therefore provided only correlative evidence linking *F. plautii* to disease states, without identifying the underlying molecular mechanisms. Bacterial surface polysaccharides are increasingly recognized as important mediators of host-microbe interactions through their ability to influence colonization, persistence, immune recognition, and activation of pattern-recognition receptors (PRRs).^62^ Consistent with this concept, several bacterial taxa enriched in IBD, including adherent-invasive *Escherichia coli* (AIEC), *Enterococcus faecalis*, *Enterococcus faecium*, and *Bacteroides fragilis*, possess surface-associated factors that enhance adaptation to the inflamed intestinal environment and modulate host immune responses.^6,34,35,63–66^ Since *F. plautii* has been proposed as a potential marker of IBD, a better understanding of its biology, morphology, and putative virulence-associated factors is needed. It may facilitate the identification of factors involved in its interaction with the host and help explain its association with IBD and other gastrointestinal disorders.

An important prerequisite for such studies is the ability to cultivate this fastidious anaerobe at a scale sufficient for downstream analyses, particularly identification of its surface antigens. Although *F. plautii* can be cultivated on solid media, larger-scale cultivation systems are required to obtain sufficient biomass for the isolation and characterization of bacterial surface components. This prompted us to investigate the growth characteristics of the strain under controlled bioreactor conditions. The studied PCM 3108 strain exhibited relatively slow growth, with cell density increasing gradually throughout cultivation and approaching a plateau after approximately 120-144 h. Such growth kinetics is consistent with previous observations that many strictly anaerobic gut bacteria require prolonged incubation under optimized conditions to achieve substantial biomass accumulation.^67,68^ To our knowledge, this is the first report of *F. plautii* preparative scale culture in liquid medium. Previous reports described conditions for 25-30 mL cultures.^69–71^ Based on the observed growth profile, a cultivation period of 144 h was selected for biomass production and subsequent PS isolation protocols, both form biomass and medium. Despite moderate culture densities, sufficient biomass was obtained for structural and functional characterization of PSs synthetised by this species.

For the first time we publish the full structure and the immunological activity of the PS produced by *F. plautii*. The *F. plautii* PCM 3108 PS appeared to be a linear polymer with the repeating unit consisting of two monosaccharides residues: [→2)-β-L-Rha*f*-(1→3)-β-L-Rha*f*-(1→]_n_. It must be emphasized that the structure is unique among biological glycans and contains rare constituents – rhamnose in furanose form. To our knowledge, this is the first report of this sugar occurring in bacteria. Very few studies have reported this form of Rha only as a product of chemical synthesis.^49,50,72^ The →2)-β-L-Rha*f* was identified as a by-product formed during the chemical synthesis of the trisaccharide repeating unit of the O-sepcific PS of *Rhizobium leguminosarum bv. trifolii* 24 LPS, as a constituent of the repeating unit synthetic analog, 6-deoxy-α-L-Tal*p-*(1→2)-β-L-Rha*f*-(1→5)-3-deoxy-D-*lyxo-*heptulosaric acid.^73,74^

Identified PS is cell-associated suggesting that it could be a part of glycolipid and is not released into the culture medium as an exopolysaccharide. Further studies are necessary to explore the presence of potential lipid anchor (or any other possible anchor) and the nature of *F. plautii* PS embeding within the cell wall. The present findings do not imply that *F. plautii* is unable to secrete exopolysaccharides (EPS) into the culture medium, since an EPS fraction was detected (Fig. S2b). Nevertheless, its high heterogeneity and low recovery prevented further structural analysis as part of this work.

Among bacterial surface-associated structures, PSs (including EPS) and glycolipids represent one of the most important interfaces between microorganisms and their environment and are important mediators of host-microbiota communication. Because it is the outermost layer of the bacterial cell envelope, PSs directly influence the accessibility of underlying cell surface components and may modulate recognition by host pattern-recognition receptors. Structural variations in bacterial glycans can profoundly affect host immune responses, bacterial colonization efficiency, and interactions with neighboring members of the gut microbiota.^75–77^ Consequently, the structure and surface presentation of bacterial PSs have emerged as important factors influencing microbial adaptation to both healthy and diseased intestinal environments.

In Gram-positive bacteria, rhamnose-containing cell wall polysaccharides (Rha-CWPS) are widespread and often constitute major components of the cell envelope; however, they are composed of rhamnopyranose residues. The most conserved subunit structures are made of 2-5 L-Rha*p* residues with alternating α-1,2- and α-1-3-L-Rha*p*. These kind of polymers have been extensively characterized in members of the genera *Streptococcus*, *Enterococcus*, *Mediterraneibacter*, *Lactococcus*, and *Lactobacillus*, where they contribute to cell wall architecture, maintenance of cell shape, bacterial growth and division, and interactions with external biological structures.^19,66,78–80^ Rha-CWPS are now considered functional analogues of wall teichoic acids and play critical roles in bacterial physiology and adaptation.^19,66,78–80^ Moreover, Rha-rich PSs participate in bacterial aggregation, bacteriophage recognition, host colonization, and interactions with surrounding microorganisms. Alterations in their composition or surface exposure can substantially modify the physicochemical properties of the bacterial surface and influence bacterial adaptation to specific ecological niches.^19,66,78–80^ Within the human gut microbiome, Rha-containing PSs are predominantly produced by opportunistic commensals and pathobionts such as *E. faecalis* and *E. faecium*, which synthesize Rha-rich Rha-CWPS consisting of conserved poly-Rha backbones with strain-specific side-chain substitutions.^66,78^ These bacteria are frequently enriched in patients with IBD, where their Rha-based surface glycans have been proposed to facilitate adhesion, biofilm formation, and sustained mucosal inflammation.^65,66,78^

Although Rha has been identified in numerous bacterial PSs, none of the previously described biological structures contained Rha*f*. The presence of Rha*f* residues therefore represents a distinctive structural feature of the *F. plautii* PCM 3108 PS. Further investigations are necessary to ascertain whether this represents a species-specific characteristic of *F. plautii*. In contrast to the more common six-membered pyranose ring, furanose residues exhibit greater conformational flexibility and can adopt a broader range of conformations.^86–88^ This increased flexibility may influence glycan chain organization and, consequently, the physicochemical properties of the polymer. The incorporation of Rha*f* residues could therefore affect PS packing and hydration, giving rise to structural features distinct from those of conventional rhamnopyranose (Rha*p*)-rich PSs. The occurrence of Rha*f* in the *F. plautii* PS therefore expands the currently recognized structural diversity of Rha-containing bacterial glycans and suggests a level of molecular organization that differs from previously described bacterial rhamnans.

Beyond its structural role, the predominance of Rha may also be relevant in the context of host-microbe interactions. Unlike many other monosaccharides present in mammalian glycoconjugates, Rha is absent from human tissues and is therefore recognized as a microbe-specific sugar.^86,89,90^ As a result, Rha-containing glycans may be particularly visible to the host immune system and can contribute to immune recognition of bacterial cells.^89,90^ Under conditions of epithelial barrier disruption, such as those observed in IBD, exposure of Rha-rich surface PSs to immune cells may facilitate innate immune activation. Consequently, Rha-containing structures have been proposed to function as pathogen-associated molecular patterns (PAMPs), potentially contributing to the maintenance of inflammatory responses and host-microbe signaling within the intestinal mucosa.^19,66,81,82^

One of the best-characterized examples is polysaccharide A (PSA) produced by *Bacteroides fragilis*, which has been shown to promote regulatory immune responses through TLR2-dependent mechanisms and the induction of IL-10-producing regulatory T cells.^91,92^ In contrast, in AIEC, surface PSs, including the O-antigen, have been implicated in bacterial persistence and host interactions during intestinal inflammation.^93^

Similarly, *M. gnavus* provides a particularly informative example of the functional diversity associated with bacterial PSs. This species, which is frequently enriched in patients with Crohn’s disease, has been shown to produce a structurally distinct Rha-containing PS, a glucorhamnan capable of stimulating TNF-α production by dendritic cells through a TLR4-dependent signalling pathway.^19^ This glucorhamnan represents one of the few examples of a gut microbial PS with documented pro-inflammatory activity and has been proposed as a potential contributor to mucosal immune activation in IBD.^19^ Importantly, not all *M. gnavus* strains exhibit identical immunological properties. Strain-dependent differences in capsular and surface-associated PSs have been correlated with distinct host immune responses, with some strains producing glycans linked to a more tolerogenic host interaction, whereas strains lacking these structures induce enhanced pro-inflammatory cytokine production and stronger immune responses *in vivo*.^83,84^ These observations indicate that relatively subtle differences in PS architecture and surface exposure may substantially influence bacterial recognition by the host. Consequently, characterization of bacterial glycans at the strain level is essential, as taxonomic identification alone may not accurately predict the biological or immunological properties of a given isolate. In this context, the identification of a structurally unique, Rha-rich surface PS in *F. plautii* provides an important starting point for future investigations into strain-specific host interactions and the potential contribution of bacterial glycans to intestinal homeostasis and inflammation.^19,83,84^

These observations demonstrate that bacterial PSs can exhibit diverse immunological activities that depend on their chemical structure and mode of presentation. This prompted us to explore imunomodulatory activities of *F. plautii* PCM 3108 PS.

To date, very limited information is available regarding the immunological properties of *F. plautii*. The only mechanistic study reported that oral administration of whole bacterial cells suppressed Th2-mediated immune responses in mice by reducing IL-4 production by splenocytes, decreasing antigen-specific IgE levels, and increasing the proportion of CD103+ dendritic cells and regulatory T cells in spleen. However, the bacterial component responsible for these effects was not identified, and the potential contribution of surface PSs was not investigated.^85,86^ Recent *in vivo* studies further support the immunomodulatory potential of *F. plautii* cells. Ogita et al. (2020)^85^ demonstrated that oral administration of *F. plautii*, a bacterial species enriched following green tea consumption, significantly alleviated dextran sulfate sodium (DSS)-induced acute colitis in mice. The protective effect was associated with reduced production of IL-17 and attenuation of Th17-mediated inflammatory responses, suggesting that *F. plautii* contributes to the maintenance of intestinal immune homeostasis. In another study, oral administration of *F. plautii* attenuated obesity-associated adipose tissue inflammation by suppressing the expression of pro-inflammatory mediator TNF-α, while improving microbial composition in guts.^86^ Collectively, these studies indicate that selected *F. plautii* strains exert predominantly anti-inflammatory effects *in vivo*, although the underlying molecular mechanisms remain poorly understood.

In the present study, we demonstrated for the first time that a PS isolated from *F. plautii* stimulates *in vitro* cytokine production in murine immune cells. Exposure of naïve BALB/c splenocytes to the PS resulted in significantly increased secretion of IL-6 and TNF-α, whereas bone marrow-derived dendritic cells (BMDCs) responded with elevated production of IL-6, TNF-α, and IL-10 only at the highest tested concentration (50 μg/mL). These findings suggest that the unique rhamnan of the *F. plautii* clinical isolate possesses immunomodulatory activity, although the response of dendritic cells appears to be concentration dependent. IL-6 and TNF-α are among the earliest cytokines produced following PRR engagement and play pivotal roles in initiating inflammatory responses, promoting leukocyte recruitment, and shaping subsequent adaptive immunity.^87^ Interestingly, BMDCs also produced IL-10 in response to the highest PS concentration, the key anti-inflammatory cytokine that limits excessive immune activation and contributes to the maintenance of immune homeostasis.^88^Similar cytokine patterns have been reported for immunomodulatory PSs isolated from other commensal bacteria and fungi, where controlled activation of innate immunity is accompanied by induction of regulatory mechanisms.^89,90^ An important finding of this study is the activation of both TLR2- and TLR4-dependent signaling pathways. TLR2 primarily recognizes components of Gram-positive bacteria, including lipoproteins, lipoteichoic acids, and certain PS-containing structures, whereas TLR4 is classically activated by lipopolysaccharide (LPS) from Gram-negative bacteria.^91^ Activation of both receptors may indicate that the PS preparation contains structural motifs or trace amounts of other polysaccharides/glycolipids capable of interacting with multiple PRRs or that receptor activation results from cooperative recognition of different molecular components. Indeed, several microbial PSs have previously been reported to activate both TLR2 and TLR4 depending on their structural characteristics, including monosaccharide composition, branching patterns, molecular weight, and higher-order conformation.

Nevertheless, the interpretation of TLR4 activation requires particular caution. Although the PS preparation underwent LPS degradation procedures, residual endotoxin activity was still detected by the Limulus Amebocyte Lysate (LAL) assay. Therefore, the possibility that the observed TLR4 activation and cytokine production were partially influenced by contaminating endotoxin cannot be excluded. This represents an important limitation of the present study because even trace amounts of LPS can induce substantial production of IL-6 and TNF-α by dendritic cells and other innate immune cells. Moreover, although the LAL assay is highly sensitive for endotoxin detection (factor C-dependent pathway), it does not necessarily distinguish between biologically active LPS and other LAL-reactive molecules, such as (1→3)-β-D-glucans (by factor G pathway).^92^ Consequently, the contribution of the purified PS itself to TLR4 activation should be interpreted with caution. The immunostimulatory activity observed for the identified *F. plautii* PS is consistent with growing evidence that bacterial surface polysaccharides can exert diverse effects on host immunity. Depending on their structure, these molecules may promote either immune homeostasis or inflammatory responses.

Therefore, the presented study extends the current knowledge by suggesting that PS fractions derived from *F. plautii* PCM 3108 may participate in host immune modulation. Given the recently reported association of *F. plautii* with IBD, the identification of a surface-associated Rha-rich PS is of particular interest. Although no direct link between this polymer and disease pathogenesis can currently be established, cell wall-associated PSs are known to influence bacterial fitness, persistence, host colonization, and immunological interactions.^66,78,79^ The unique combination of a Rha-rich composition, the presence of Rha*f* residues, and the close association of the polymer with the bacterial surface suggest that this PS may represent an important determinant of *F. plautii* biology. Future functional studies are required to determine whether this structure contributes to host-microbiota interactions and whether it plays a role in the ecological success of *F. plautii* within the dysbiotic intestinal microbiota characteristic of IBD. Further studies should cover all possible virulence factor, not only PS, to link observed general impact of this species on disease progression; where enrichment of this species has been reported in patients with IBD, IBS, CRC, and other gastrointestinal disorders.^5,93–95^

## Conclusions

Our work identifies the unique and rare rhamnofuranose-containing cell-associated PS of the *F. plautii* clinical isolate and provides the first insight into the glycobiology of this increasingly recognized gut bacterium. The discovery of this structurally distinct glycan expands the repertoire of known bacterial surface PSs in the gut microbiota and underscores the potential importance of microbial glycans as determinants of bacterial fitness, niche adaptation, and host-microbe interactions. Further studies are required to elucidate its biological functions and contribution to intestinal microbial ecology.

## Acknowledgments

The authors thank Jarosław Ciekot (Ludwik Hirszfeld Institute of Immunology and Experimental Therapy in Wroclaw) for determining the average molecular mass of the PS, and Paweł Dąbrowski for technical support during part of GC-MS analyses. We also thank Andrej Sinica (University of Chemistry and Technology Prague) and Göran Widmalm (Stockholm University) for consultation on the synthesis and structural analyses.

## Declaration of generative AI use

The authors used LeapSpace during manuscript preparation to support literature searching, literature summarization, and language editing. All information obtained through the platform was critically evaluated against the original publications, and all scientific interpretations, conclusions, and final text were reviewed and approved by the authors. The authors take full responsibility for the content of the manuscript.

## Data Availability Statement

The authors confirm that the data supporting the findings of this study are available within the article and its supplementary materials. **CRediT: Daria Artyszuk:** Writing – review & editing, Writing – original draft, Visualization, Validation, Supervision, Methodology, Investigation, Data curation, Conceptualization, Formal analysis, Resources, Funding acquisition; **Marcelina Pyclik:** Writing – review & editing, Writing – original draft, Visualization, Validation, Methodology, Investigation, Data curation, Conceptualization, Formal analysis, Resources; **Pawel Migdal:** Writing – review & editing, Visualization, Validation, Methodology, Investigation, Data curation, Conceptualization, Formal analysis, Resources; **Tomasz Goszczynski:** Writing – review & editing, Writing – original draft, Visualization, Validation, Methodology, Investigation, Data curation, Conceptualization, Formal analysis, Resources; **Sabina Gorska:** Writing – review & editing, Validation, Methodology, Data curation, Conceptualization, Resources; **Wojciech Jachymek:** Writing – review & editing, Writing – original draft, Visualization, Validation, Methodology, Investigation, Data curation, Conceptualization, Formal analysis, Resources; **Jolanta Lukasiewicz:** Writing – review & editing, Writing – original draft, Visualization, Validation, Methodology, Investigation, Data curation, Conceptualization, Formal analysis, Resources, Funding acquisition.

