## Supplementary Materials for "Insights into the glycobiology of *Flavonifractor plautii* PCM3108 clinical isolate: from morphology to characterization of a rare rhamnofuranose-containing cell-associated polysaccharide"

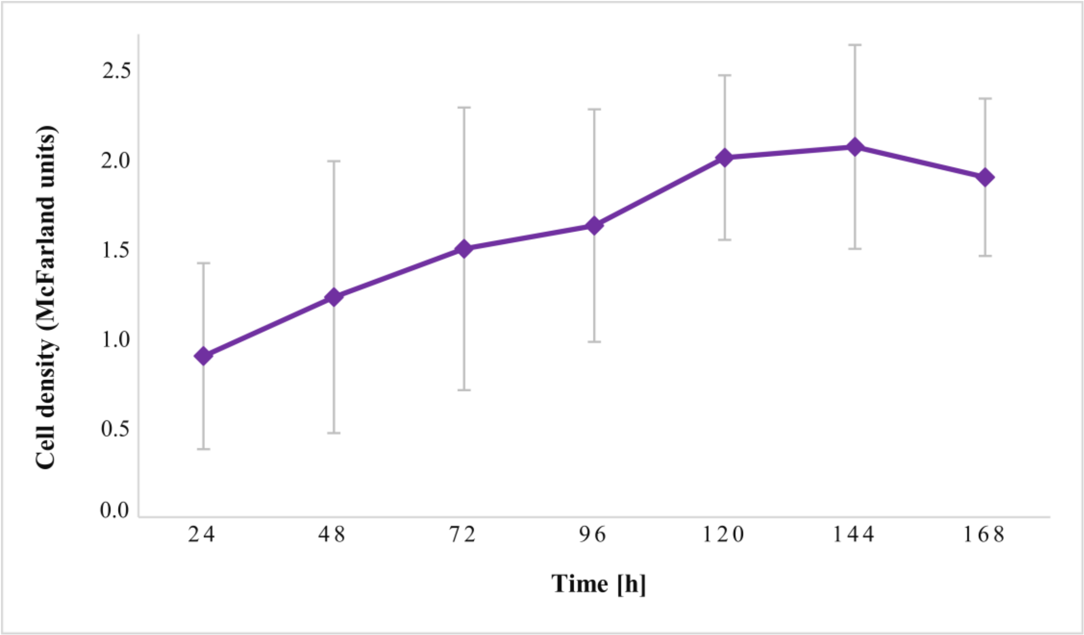


**Fig. S1.** Growth kinetics of *F. plautii* PCM 3108 for anaerobic culture in 4 L bioreactor in BHI medium at 37°C. Data are presented as mean ± SD from three independent cultures. Cell density is expressed in McFarland units.

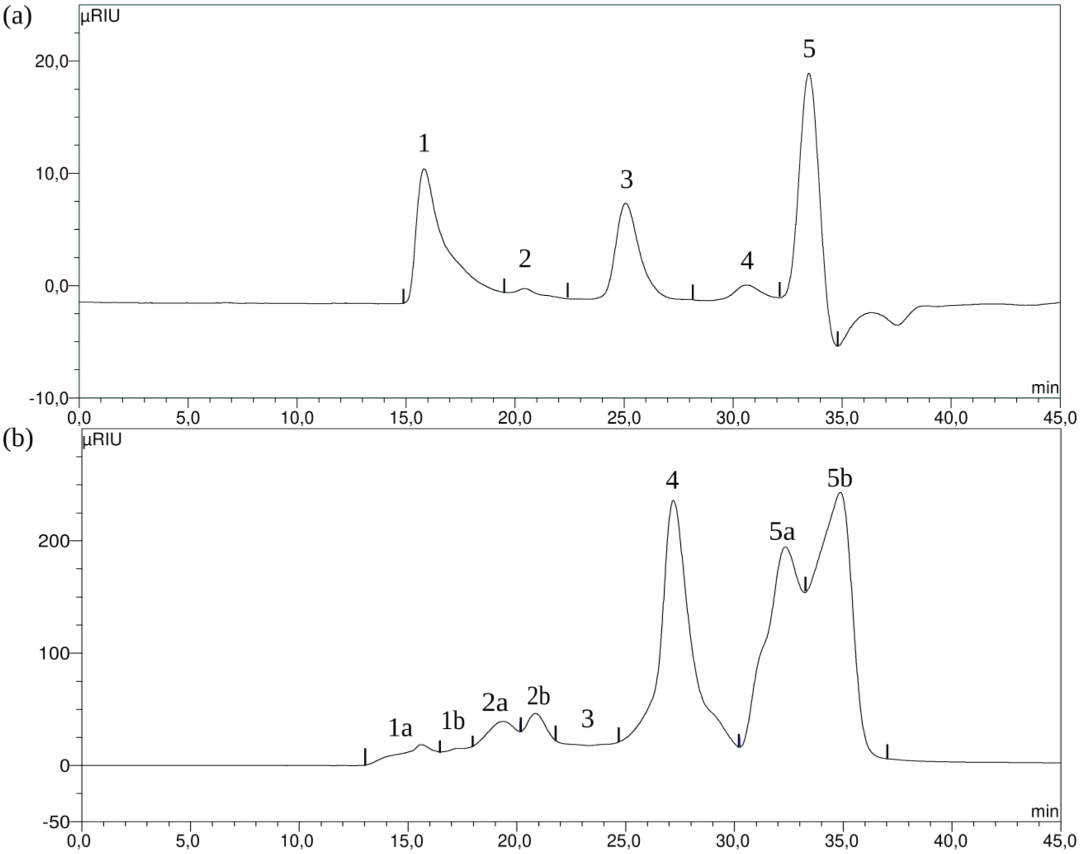


**Fig. S2.** Chromatograms of *F. plautii* PCM 3108 polysaccharide samples isolated from bacterial mass (a) and culture medium (b). TSKgel® G2500PW column (7.5 × 60 cm) was used for size exclusion chromatography.

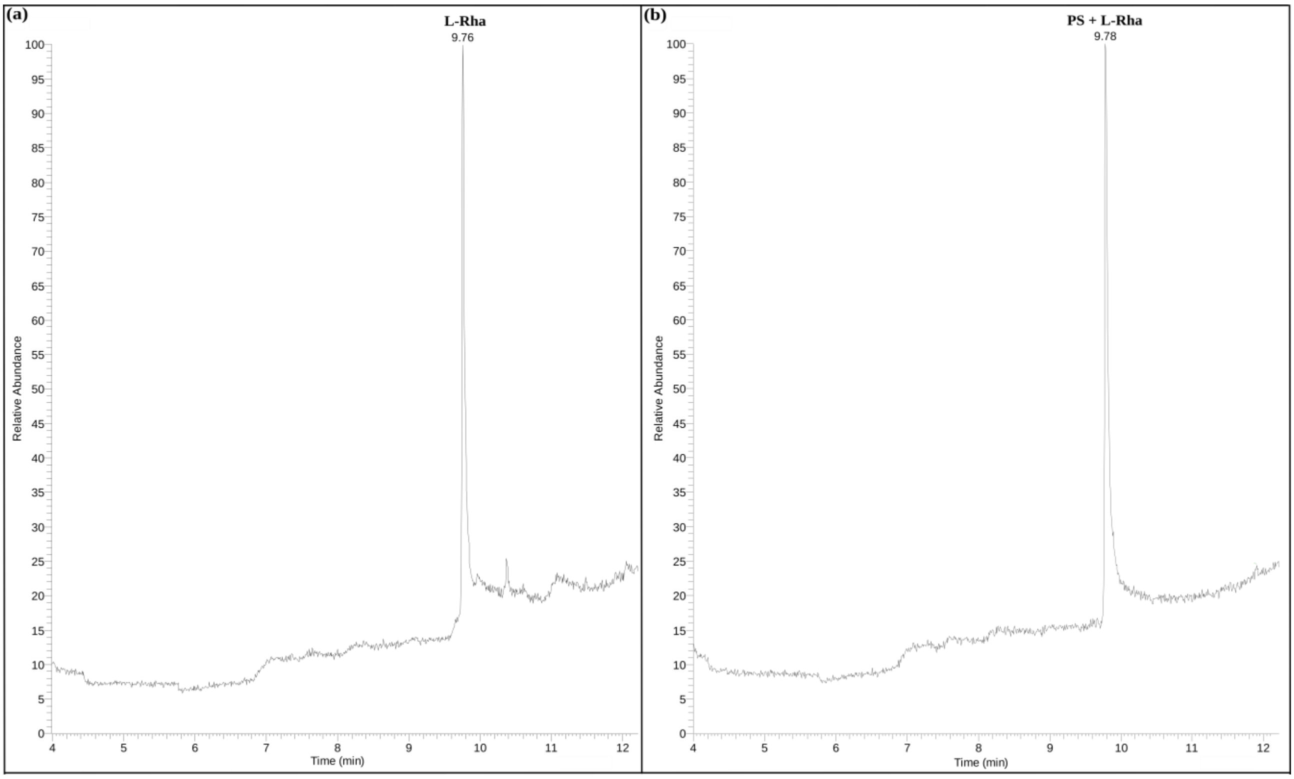


**Fig. S3.** Chromatogram of the alditol acetates of the *F. plautii* PCM 3108 PS components subjected to sugar analysis (a), and the PS derivatives spiked with alditol acetate of the Rha standard (b).

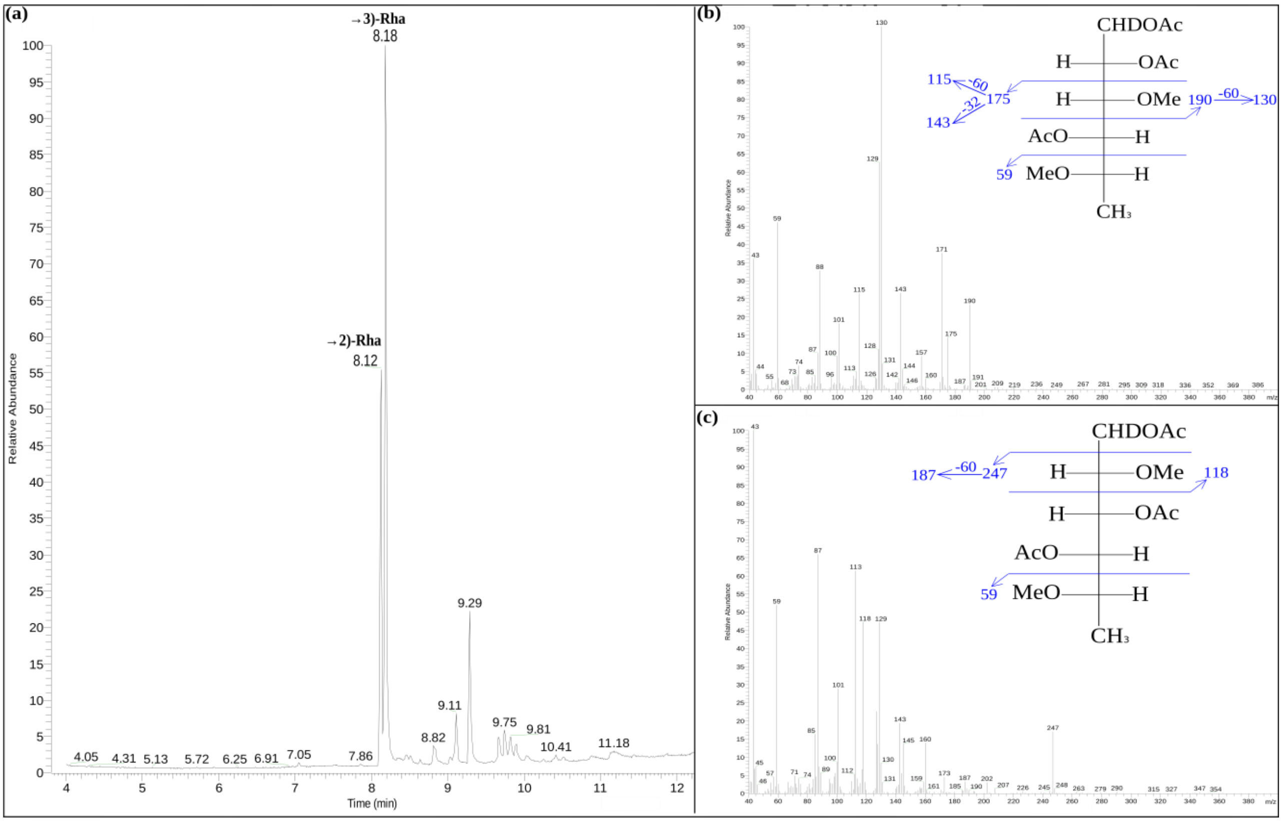


**Fig. S4. Methylation analysis of the *F. plautii* PCM 3108 PS.** Chromatogram of the partially methylated alditol acetates (PMAA) of the *F. plautii* PCM 3108 PS components (a). Mass spectra of the PMAA of the →2)-Rha*f* (b), and →3)-Rha*f* (c).

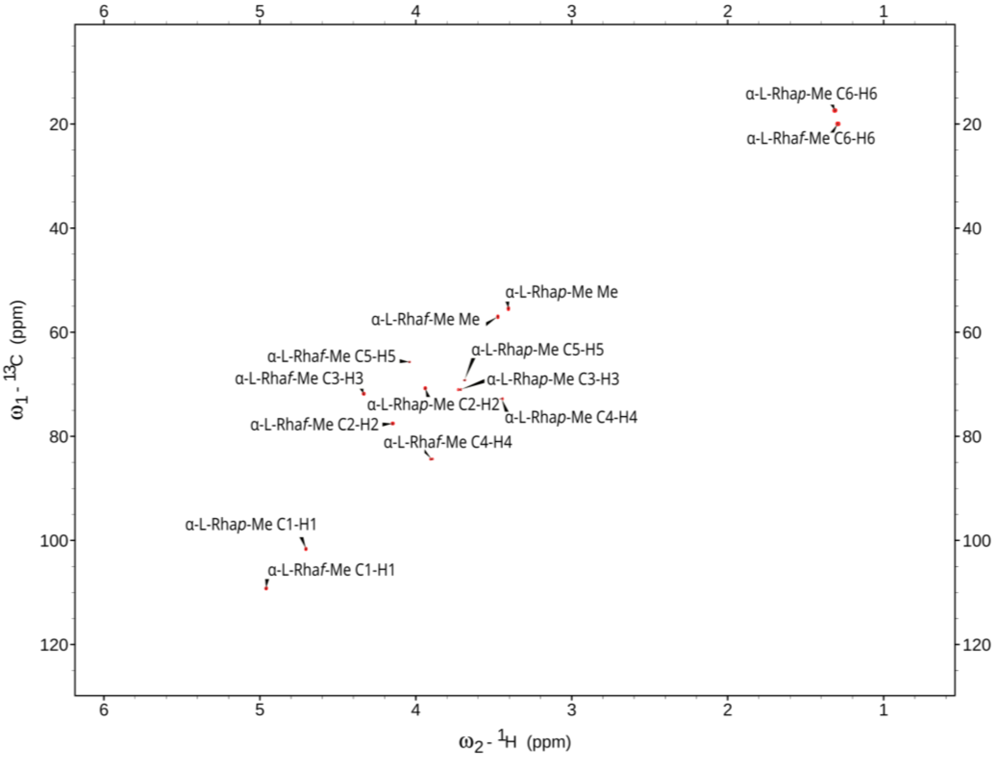


**Fig. S5.** The $^{1}H$,$^{13}C$ HSQC-DEPT (298 K) spectrum of the mixture of synthesized methyl α-L-rhamnofuranoside (α-L-Rha*f-Me*) and methyl α-L-rhamnopyranoside (α-L-Rha*p-Me*). The numbers refer to protons and carbon atoms in the appropriate residues as shown in the Supplementary Table S1.

**Table S1.** $^{1}H$ and $^{13}C$ NMR chemical shifts of synthesized methyl α-L-rhamnofuranoside and methyl α-L-rhamnopyranoside.

| **Chemical shifts (ppm)** | | | | | | | |
| --- | --- | --- | --- | --- | --- | --- | --- |
| **Residue[#]** | **H1**<br>**C1** | **H2**<br>**C2** | **H3**<br>**C3** | **H4**<br>**C4** | **H5**<br>**C5** | **H6**<br>**C6** | **Me** |
| α-L-Rha*f-Me* | 4.96<br>109.2 | 4.15<br>77.6 | 4.34<br>71.8 | 3.90<br>84.4 | 4.00<br>65.7 | 1.29<br>20.0 | 3.47<br>57.0 |
| α-L-Rha*p-Me* | 4.70<br>101.6 | 3.94<br>70.9 | 3.72<br>71.7 | 3.45<br>72.8 | 3.69<br>69.2 | 1.31<br>17.4 | 3.41<br>55.5 |

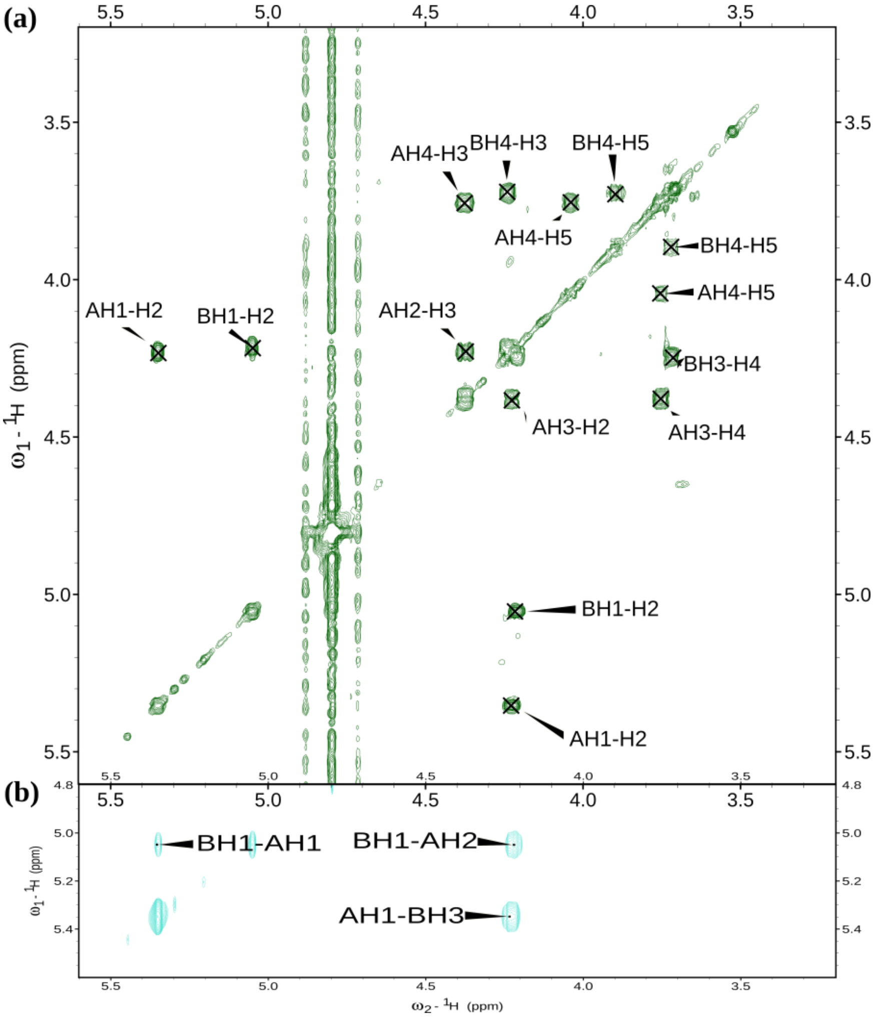



**Fig. S6** Parts of the $^1H$ 600 MHz spectra of the *F. plautii PS* with assignments: COSY (a), and NOESY (b). The capital letters refer to carbohydrate residues, as shown in Table 1. The numbers refer to protons and carbon atoms in the appropriate residues. The NOESY signals assignments confirm the inter-residue connectivities.
